# Structural insights into the mechanical coupling of Kinesin-3s

**DOI:** 10.64898/2026.12.10.772913

**Authors:** Alice Bittleston, Vincent Crozet, Himanshu Pandey, Fanomezana Moutse Ranavaison, Stephanus Steven Suherman, Joe G Greener, Kerrie E. McNally, Samya Aich, Daniel Zhang, Sami Chaaban, Carole Seum, Marcos Gonzalez Gaitan, Michal Wieczorek, William O. Hancock, Vicente Jose Planelles-Herrero, Anne Houdusse, Emmanuel Derivery

## Abstract

Polarized transport, a hallmark of all living cells, depends on microtubule polarity and the regulation of kinesin motors. Here, we investigated how the conserved loop 8 (L8) of the *Drosophila* kinesin-3 Klp98A tunes its motor activity. Klp98A transports PI(3)P-positive signalling endosomes along the anaphase central spindle during *Drosophila* Sensory Organ Precursor cell division. Since these endosomes contain the cell fate determinants Notch and Delta, this contributes to an asymmetric cell fate. We studied a new mutant, Klp98A Δ6, carrying a two amino-acid deletion and one amino-acid substitution within the L8 site, previously thought to be involved in microtubule binding. *In vivo*, Klp98A Δ6 localizes to endosomes like wild-type, yet abolishes biased endosome transport, phenocopying Klp98A loss. To understand the mechanistic basis of this mutation, we combined *in vitro* reconstitutions, single-molecule motility and structural approaches. We found that Klp98A Δ6 binds microtubules with near-wild-type affinity but fails to move processively, explaining the loss-of-function phenotype in flies. Rapid-kinetics stopped-flow measurements revealed that the defect arises mainly from altered ADP-release kinetics, indicating disrupted communication between L8 and the nucleotide-binding pocket. A combined X-ray crystallography and Cryo-EM approach revealed that mutations in L8 remodel contacts and perturb the kinesin central beta-sheet, which propagates a long-range rearrangement to the catalytic core, and thereby uncouples nucleotide exchange from the conformational transitions that support stepping. Guided by these structures, we designed a compensatory additional mutation that restores processive movement in a Klp98A Δ6 double mutant. Together, our work identifies L8 as an allosteric control point in kinesin-3 motors and explains how local perturbations are transmitted to the catalytic cycle to gate processivity, providing a general framework for regulating polarized transport in cells.

## Introduction

While diffusion tends to homogenize cellular contents into an amorphous soup, cells are ordered into functional compartments and regions. In eukaryotes, a major contributor to this cellular organisation is the cytoskeleton. Intrinsic and extrinsic cues impart polarity to cytoskeleton tracks in the cytosol, then molecular motors navigate this polarised network to carry specific cargos to the right place at the right time. This molecular ballet orchestrates the polarised trafficking of organelles, vesicles, mRNAs, and macromolecules and is therefore critical for cell function.

Members of the Kinesin-3 family, which transport cargos towards microtubule (MT) plus ends, have emerged as major players in the polarized transport of vesicles and organelles. For instance, in mammals, Kif16B has been shown to control the polarized transport of early endosomes to dendrites in neurons and therefore the surface availability of AMPAR receptors^1^, as well as to control FGF trafficking and thus signalling during early embryonic development ^2^. Furthermore, Kif16B’s *Drosophila* homolog, Klp98A, has been shown to control the polarized transport of signalling endosomes during the asymmetric cell division^3^.

A long-lasting question in the motor field is to understand what structural characteristics make a given motor optimized to its task. For instance, it’s been proposed that Kinesin-3s are particularly adapted to transport vesicles compared to other kinesins because they simultaneously possess a high-affinity microtubule-binding interface and can sustain long runs before detachment (also known as high processivity)^4,5^.

Out of the different regions of kinesins, the L8-β5 lobe has been described as a key element for a wide variety of functions specific to the mechanochemical cycle of each kinesin family^6^. Structurally, the L8-β5 constitutes part of the interface between the kinesin and microtubules, specifically the interactions with the β subunit of tubulin. This region is particularly interesting because while it is poorly conserved among the different kinesin classes, it is very well conserved within each kinesin subfamily, thereby potentially enabling some properties specific to certain subfamilies (see Fig. 1a, Fig. S1a for extended alignment, and also ref. ^6^). For instance, direct comparison by Cryo-Electron Microscopy (Cryo-EM) revealed that the kinesin-3 KIF1A makes additional contacts between the L8-β5 region and microtubules compared to the Kinesin-1 Kif5A^7^, these additional contacts are thought to be mediated by positive residues (e.g. R167/R169 in KIF1A) binding to the negatively charged surface of microtubules. Conversely, specific sequences within the β5a and the L8b lobe of Kinesin-1 have been linked to their ability to interact differentially with the tubulin-α C-terminus tail depending on its tyrosination state ^8^. Additionally, the L8 linker has been recently shown to participate in the fine modulation of kinesin-1 and kinesin-3 activity on MAP9 decorated microtubules^9^.

**Figure 1:**
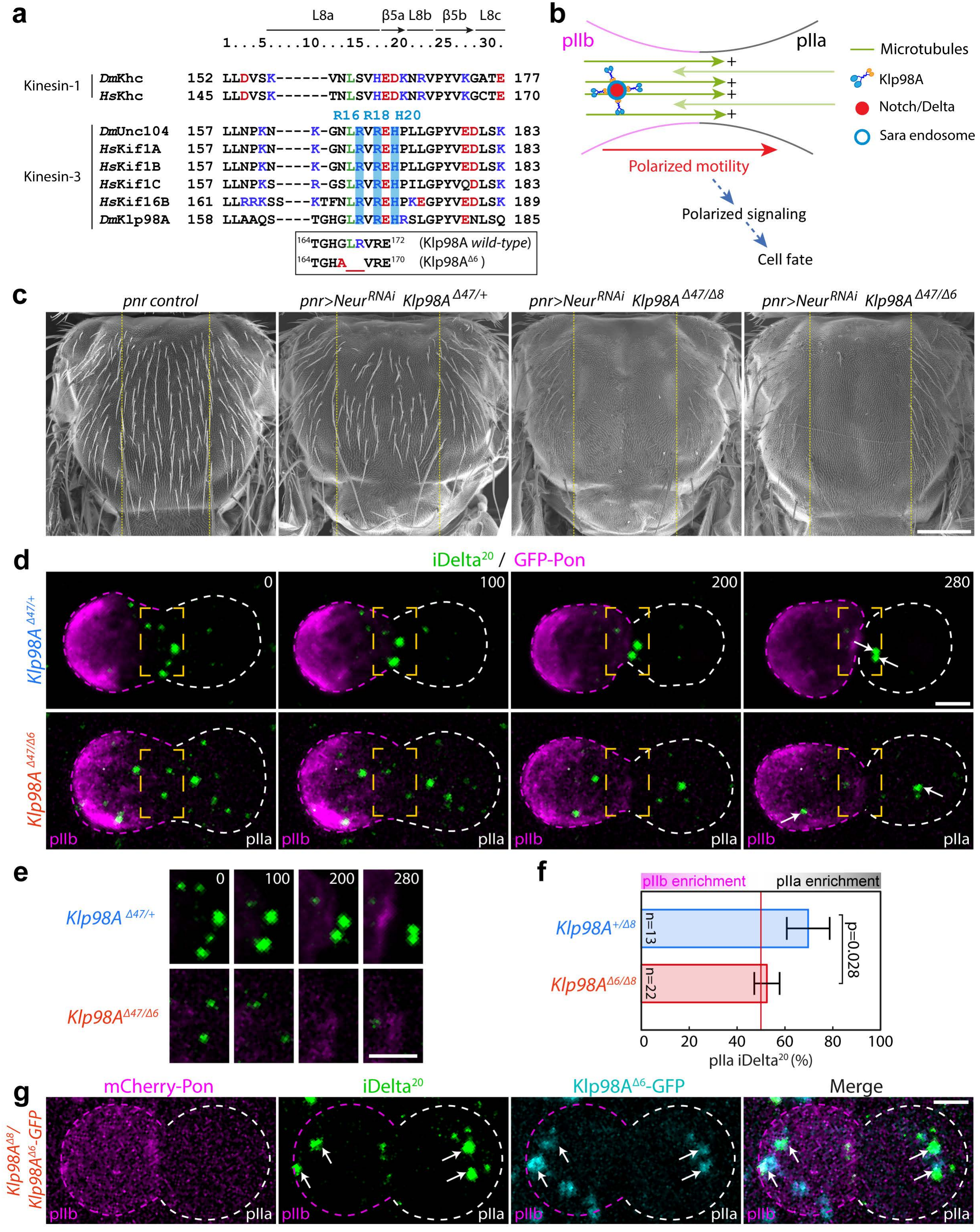
Klp98A^Δ6^ phenocopies a Klp98A loss of function in flies. (a) Sequence alignment comparing various kinesins-1 and 3 (see also Figure S1). Note the conservation of residues R169 amongst Kinesin-3s, and the conservation of the L168 (green) amongst all kinesins. (b) Cartoon illustrating the SOP model system. In SOP cells, the anaphase spindle is asymmetric, with a higher density of microtubules on the anterior (pIIb) side of the spindle. Since Sara endosome motility is only controlled by the plus-end motor Klp98A, a kinesin-3, this microtubule asymmetry induces polarized motility of Sara endosomes and their preferential segregation into the pIIa daughter cell. As Notch and its ligand Delta traffic through Sara endosomes at that time, this induces a bias in signalling between the two daughter cells, which ultimately contributes to cell fate asymmetry in the bristle lineage. (c) Scanning EM in the central region of the notum in flies of indicated genotype (*panier* region: yellow dashed lines). Note that the *Klp98A^Δ47/Δ8^* amorph mutant, which does not express any Klp98A protein^3^, displays the same bristle phenotype as the *Klp98A ^Δ47/Δ6^* mutant when combined with *Neuralized* depletion. (d,e) Dividing SOPs of indicated genotypes were imaged live by spinning disk confocal microscopy. iDelta^20^ (see methods) is used as a marker of Sara endosomes, and Pon labels the anterior pIIb cell. Dashed line: cell outlines. Orange rectangles in (d) indicate the central spindle region, which is enlarged in (e). Note that Sara endosomes are not targeted to the central spindle region in *Klp98A^Δ47/Δ6^* flies, contrary to Klp98A*^Δ47/+^* controls. Also note that while Sara endosomes segregate asymmetrically into the pIIa daughter cells in *Klp98A^Δ47/+^* controls, they segregate symmetrically in *Klp98A^Δ47/Δ6^* flies (arrows in d). (f) Percentage of total Sara endosomes found in pIIa cell at the end of mitosis. Statistics: Mann–Whitney test. (g) The Δ6 mutation does not alter Klp98A recruitment onto Sara endosomes *in vivo*. Sara endosomes (iDelta^20^) were imaged in *Klp98A^Δ6^-GFP* knockin SOPs. Klp98A is the sole motor responsible for endosome-targeting to the central spindle and cargo recruitment is a classically used proxy of kinesin activation, as cargo recruitment is well known to alleviate kinesin autoinhibition. Thus, the intensity of Klp98A signal on Sara endosomes can be used as a proxy for kinesin recruitment/ activation. To maximise our chances to see an eventual difference, we specifically looked for a particular situation where we would have an identical number of iDelta endosomes in the same confocal plane, but in each cell (in other words, we have a symmetric situation, where two endosomes made it to the right cell and two made it to the wrong cell, but all within the same plane, so depth cannot affect fluorescence measurements). Even in this best-case scenario, we could not detect any dramatic difference in terms of Klp98A*^Δ6^* intensity between the endosomes in each daughter cell, indicating that the erroneous targeting of Sara endosomes into the pIIb daughter cell in *Klp98A^Δ6^* mutants is not due to them having less Klp98A at their surface. Scale bars: 200 µm (c), 3 µm (d,g) and 3 µm (e).

The L8-β5 lobe has also been proposed to be involved in a molecular hallmark of kinesins, namely the allosteric coupling between microtubule binding and ATP hydrolysis. Indeed, it has been shown for kinesin-1 that the two β5 sheets and the L8 loops are involved in the coordination between the α3 helix movement and the rearrangement of the switch-I into a β-sheet during the binding of ATP into the nucleotide pocket, which results in the closure of the nucleotide pocket ^6^. Moreover, the role of the β5-L8 region to modulate the distance between switch-I and switch-II has been established for several kinesin classes including kinesin-13 ^6,10,11^. The latter traps the nucleotide pocket of the kinesin in an open state^6,11^. But, while the β5-L8 lobe is perfectly positioned to bridge the structural changes triggered by the binding of the motor to microtubules with structural changes occurring inside the nucleotide pocket, whether it acts as a discrete allosteric lobe controlling ATPase activity upon microtubule binding remains elusive. While the C-terminal sequence of the loop involved in MT-binding is rather conserved among kinesin-3 and seems to anchor motor to microtubules^12^, the N-terminal sequence is less conserved among kinesin-3 (Fig. 1a, Fig. S1), calling into question the role of this variable sequence in setting up motor properties.

A very convenient model system to study the structure/function relationship of Kinesin-3s is the polarized transport of Sara signalling endosomes during the asymmetric division of *Drosophila* Sensory Organ Precursors (SOPs). SOP cells undergo several rounds of asymmetric cell division to give rise to the mechanosensory bristles on the adult fly. In this system, the motility of Sara endosomes is controlled by the +end directed kinesin-3 Klp98A, the fly homolog of Kif16B. But since the anaphase spindle is asymmetric, with a higher density of microtubules on the anterior pIIb side, this induces the polarized segregation of Sara endosomes into the pIIa daughter cell^3^ (see Fig. 1b). Since Sara endosomes contain the cell fate determinant Notch and its ligand Delta, this polarized trafficking even contributes to asymmetric cell fate determination in the bristle lineage^3,13–16^. Critically, a key feature of this system is that kinesin-3 Klp98A is required for the motility of Sara endosomes, at least during division, as Sara endosomes are diffusive in Klp98A null mutants^3^. This makes this system very attractive for biochemical studies of motors as one can directly link *in vivo* observations with *in vitro* studies, as there are no tug-of-war situations to consider with other motors.

Here, we leveraged the elucidation of the molecular mechanism by which a two amino-acid deletion and one amino-acid substitution within L8-β5 lobe in Klp98A leads to an amorph phenotype *in vivo* to gain further insight into this region in the *wild-type* motor. Specifically, we found that the very conserved R169 within L8a (R167 in KIF1A) does not play a major role in the interaction with microtubules. Rather, our data indicate how this region is key for the mechanical coupling between events in the nucleotide- and microtubule binding sites. Specifically, we reveal the key anchoring role of a well conserved Leucine (L168) into the internal hydrophobic pocket as a major allosteric point of control in the motor cycle.

## Results

### Klp98A^Δ6^ mutation abolishes Sara endosome motility in vivo

Previously, we developed a panel of Drosophila mutants to study Klp98A loss of function: Klp98A^Δ^^47^ and Klp98A^Δ8^ are null mutants^3^, while Klp98A^Δ^^6^ displays a G to C substitution followed by a six base-pair deletion, resulting in the amino acid sequence being modified from ^164^TGH**GLR**VRE^172^ to ^164^TGH**A__**VRE^172^ (see Fig. S1b). Conveniently, R169 corresponds to R167 in KIF1A (see Fig. 1a and Fig. S1a for alignment with other kinesins), meaning the Δ6 mutant is ideal for assessing the importance of the L8-β5 lobe, and the positively charged residues within, for Klp98A activity in a physiologically relevant context.

Importantly, while Klp98A^Δ6^ is expressed at wild-type levels in Drosophila, trans-heterozygous Klp98A^Δ47/Δ6^ and Klp98A^Δ47/Δ8^ flies both showed penetrant fate phenotypes in the bristle lineage of the notum in combination with Neuralized depletion (see ref.^3^, and also Fig. 1c). This bristle phenotype indicates that polarized trafficking of Notch-containing Sara endosomes, which is known to depend on Klp98A activity, may be compromised in Klp98A^Δ6^ mutants. To test this hypothesis, Sara endosomes were labelled using a fluorescent anti-Delta antibody pulse chase (iDelta^20^) and tracked through SOP divisions^3,17^. As expected, while wild-type Klp98A was sufficient for endosomal targeting to the central spindle and asymmetric dispatch into the pIIa daughter cell, endosomes remained diffusive in the cytosol of SOPs expressing Klp98A^Δ6^, with no obvious targeting to the central spindle (Figs. 1c, d for central spindle inset, see also Supplementary Movie 1). Consequently, the endosomes were no longer asymmetrically distributed following cytokinesis (Fig. 1d, quantified in Fig. 1f), explaining the bristle phenotype (Fig. 1c and ref.^3^). Altogether, these results suggest that the 3 residues affected within the L8-β5 lobe in Klp98A^Δ6^ are critical for Klp98A activity.

One trivial explanation to explain the lack of spindle targeting and asymmetric segregation of Sara endosomes is that Klp98A^Δ6^ can no longer bind to endosomes. To test this hypothesis, we generated Klp98A^Δ6^-GFP knock-in flies and examined the subcellular localisation of Klp98A^Δ6^-GFP in a Klp98A null background (Fig. 1g). We found that Klp98A^Δ6^-GFP localizes to Sara endosomes, and this no matter in which daughter cell they are segregated (Fig. 1g). This indicates that the Δ6 mutation is not affecting the endosome recruitment of the motor, but rather its motile properties, in agreement with the roles of the L8-β5 lobe previously proposed for other kinesins. We thus decided to study this mutant in mechanistic detail to gain new insights into this key region in the *wild-type* kinesin-3s.

### Klp98A^Δ6^ binds to microtubules like its wild-type counterpart, but is immobile

To understand the impact of the Δ6 mutation on the motor function of Klp98A, we first assessed the impact of the Δ6 mutation on the affinity of Klp98A for microtubules, given that the β5-L8 lobe has been proposed to mediate motor::microtubule interactions^18^. We thus purified the motor domain of Klp98A and Klp98A^Δ6^ in a monomeric form (Fig. 2a, see also methods and Fig. S2a for representative gels of all the purified proteins used in this study). Small-angle X-ray scattering (SAXS) revealed that the Δ6 mutation does not impact folding of this motor domain (Fig. S2b), which is consistent with the fact that the protein expression level of Klp98A^Δ6^ is similar to the wild-type in flies^3^. Importantly, co-sedimentation assays in both high-affinity nucleotide states (AMPPNP, Fig. 2b and nucleotide-free, Fig. 2c, respectively) revealed no significant difference in the binding of the mutant motor domain to microtubules compared to the wild-type in either state. This indicates that the Δ6 mutation does not alter the ability of Klp98A to strongly bind to microtubules.

**Figure 2.**
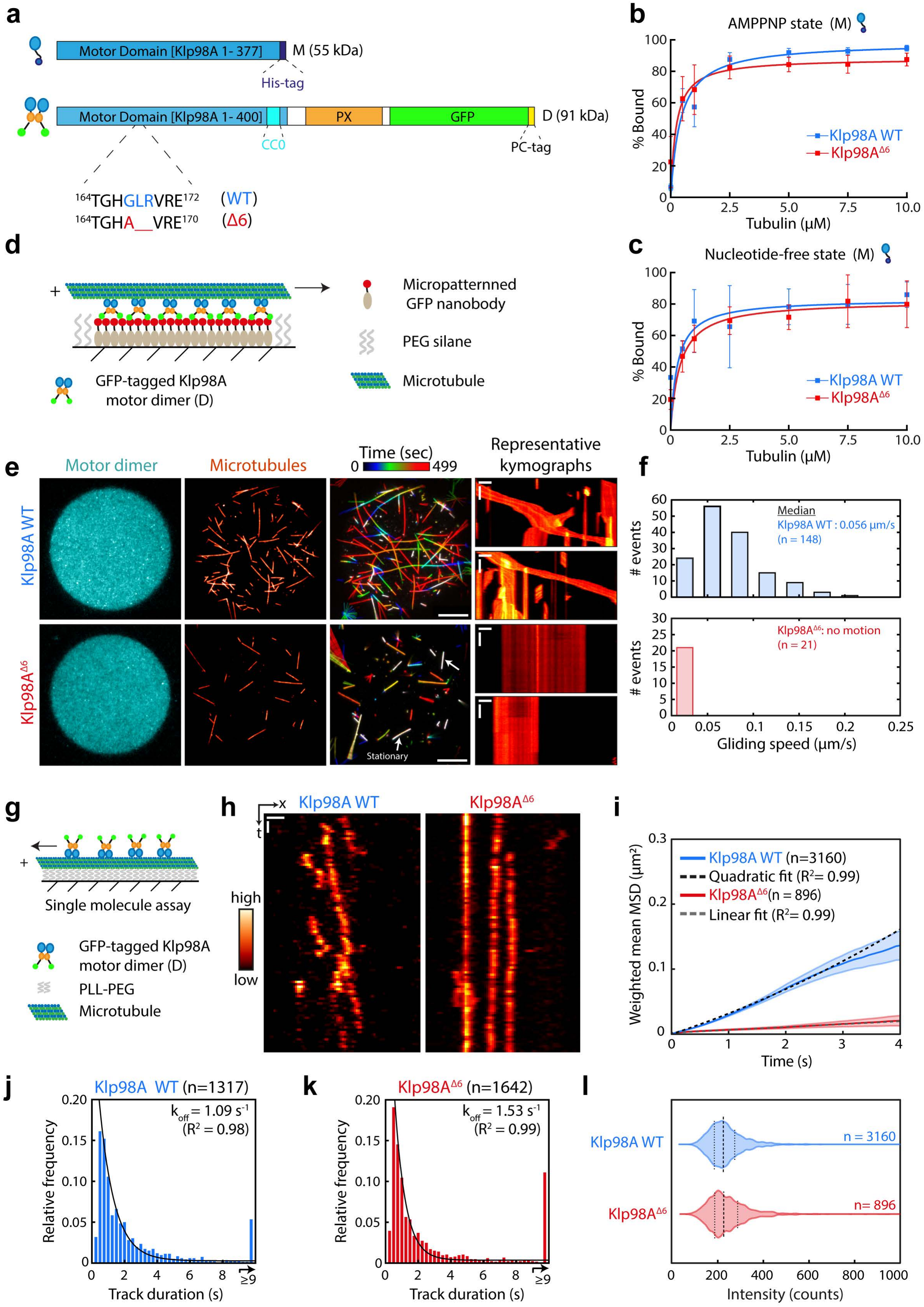
Klp98A^Δ6^ binds to microtubules but lacks motility *in vitro* (a) Cartoon illustrating the constructs used in this study (see also Fig. S2). Monomeric Klp98A motor domain is composed of residues 1-377 of Klp98A followed by a His purification tag. The corresponding dimeric construct is composed of the motor domain and the first half of the first coiled coil (residues 1-400) which is sufficient for dimerization, followed by the Klp98A PX domain, GFP as well as the PC purification tag. The position of the Δ6 mutation is figured. (b,c) Microtubule co-pelleting assays with purified monomeric Klp98A motors in the presence of the non-hydrolysable AMPPNP ATP analog (b) or without nucleotides (c). The Δ6 mutation does not affect steady state affinity of Klp98A for microtubules. (d) Principle of the refined gliding assay used in this study. Anti-GFP nanobodies are micropatterned as disks onto a glass coverslip passivated with PEG-Silane (see methods). Dimeric, GFP tagged Klp98A motors are then added, followed by fluorescent microtubules stabilized with GMPCPP and imaging by TIRFM. (e) Gliding assay as in (d) with indicated GFP-tagged motors (see also Supplementary Movie 2 and kymographs displayed in the far-right panels). A time projection with a Rainbow LUT is shown, where any moving microtubules will appear in various shades of colours, while stationary microtubules would appear white. (f) Quantification of the gliding speed of microtubules in the experiment shown in (e). Note that while with *wild type* Klp98A, microtubules adhere and glide onto the micropattern, microtubules are static in Klp98A^Δ6^, indicating a complete lack of motility of this mutant. (g) Principle of the single molecule motility assay used in this study. Fluorescent microtubules stabilized with GMPCPP are adsorbed passively onto a glass coverslip passivated with PLL-PEG (see methods). Dimeric, GFP tagged Klp98A motors are then added in the presence of ATP and imaged by TIRFM. (h) Representative kymographs of motility events of *wild-type* Klp98A and Klp98A^Δ6^ motor domains on microtubules. For visualisation purposes, images of GFP motors were processed with a Wavelet “à trous” denoising filter (see methods). (i) Weighted average Mean Square Displacement (MSD) of particles as a function of delay time for both *wild-type* and Δ6 motor domains on microtubules (Dark line, weighted mean; lighter area, SEM; n, number of individual particle tracks averaged. See methods). Dashed line corresponds to the best fit model: quadratic fit for the *wild type*, indicating processive motility combined with diffusion, and linear fit for Klp98A^Δ6^, indicating pure diffusion. (j,k) Distribution of the duration of binding in both conditions. Exponential fits (dark lines) give k_off_=1.09±0.09 s^-1^ for *wild-type* Klp98A and k_off_=1.53±0.11 s^-1^ for Klp98A^Δ6^ (mean ± 95% confidence interval). (l) Intensity distribution of the particles considered in the single particle motility analysis. Note that both distributions are similar suggesting that difference in particle motility cannot be ascribed to difference in oligomerisation/aggregation. Note that Klp98A^Δ6^ completely lacks motility at the single particle level, despite binding to microtubules and having unbinding kinetics similar to *wild-type*. Scale bars: 10 µm (e), 2 µm/100 s (e, kymograph panels) and 10 µm / 1 s (h).

We then investigated the impact of the Δ6 mutation on the motility characteristics of Klp98A since Sara endosomes fail to localize to spindle microtubules in Klp98A^Δ6^ mutants (Fig. 1). For this, we purified a dimeric construct by truncating Klp98A in the middle of its first coiled-coil (AA 1-400), which is required for efficient dimerization in kinesin-3s^4^. This construct thus contains the endogenous dimerization sequence of Klp98A, and additionally features a GFP for imaging as well as Klp98A’s PX domain, acting as a linker (see Fig. 2a). We first assessed the motile characteristics of Klp98A^Δ6^ in an established “gliding assay”, where motors are anchored to the coverslip at high density and collectively move stabilized microtubules (Fig. 2d). To ensure that all kinesins are properly oriented (i.e. “facing up”), we capitalized on our recently developed motor micropatterning method^19^: we micropatterned anti-GFP nanobodies onto a glass coverslip in a disc shape, which was then used to recruit dimeric motor constructs via their GFP tag (Fig. 2d,e). In agreement with our findings that the Δ6 mutation does not affect the affinity of the motor for microtubules, we found that microtubules specifically bound to micropatterns of both wild-type and Δ6 dimers in the presence of ATP (Fig. 2e). However, while microtubules displayed gliding at a median speed of 0.056 µm/s for the wild-type, microtubule gliding was completely abolished by the Δ6 mutation (Figs. 2d,f, Supplementary Movie 2). This indicates that the Δ6 mutation dramatically affects the ability of Klp98A to move microtubules, but not its ability to bind to them, in good agreement with our results with monomeric motors (Fig. 2 b,c).

To investigate further the molecular basis of the absence of motility in Klp98A^Δ6^ mutants, we performed single molecule motility assays of purified motor dimers on immobilized microtubules (Fig. 2g). This assay is more appropriate to investigate binding kinetics of single molecules compared to the gliding assay as it avoids concerns about avidity and collective motility effects. Wild-type Klp98A motors displayed characteristic processive motility at the single molecule level (Fig. 2h, see also Fig. 2i and methods for Mean Square Displacement (MSD) analysis of single molecule trajectories). In sharp contrast, Klp98A^Δ6^ motors bound to microtubules remained immobile, only exhibiting mild diffusional motion, as demonstrated by the linearity of the MSD curve as a function of delay time (Figs. 2 h,i, Supplementary Movie 3). Analysis of residence time on microtubules revealed similar values for the off-rate of the motor for microtubules (k_off_= 1.09 ± 0.09 s^-1^ for wild-type Klp98A versus 1.53 ± 0.11 s^-1^ for Klp98A^Δ6^; Figs. 2j,k and methods). Importantly, we verified that the fluorescence intensity of the particles in these samples was similar (Fig. 2l), indicating that the absence of motility of Klp98A^Δ6^ was not due to aggregation or oligomerisation artifacts. Taken together, these data demonstrate that the Δ6 mutation results in the loss of Klp98A motility while not affecting its affinity for microtubules.

### Klp98A^Δ6^ displays uncoupling between ADP release and stepping

Since Klp98A^Δ6^ completely lacks motility while retaining affinity for microtubules, we hypothesized allosteric disruption of the ATPase cycle despite the ATP binding pocket being situated far away from the Δ6 mutation. We first measured basal ATPase activities (i.e. without microtubules) and found a 2-fold faster rate between wild-type Klp98A (*k*_cat_ = 0.023 ± 0.001 s^-1^) and Δ6 mutant monomeric motor domains (*k*_cat_ = 0.011 ± 0.001 s^-1^, see also Fig. 3a for the canonical ATPase cycle of kinesin motors for reference, and Fig. 3b). We then compared the microtubule-stimulated ATPase activities and found a 2.8-fold slower rate between wild-type Klp98A (*k*_cat_= 5.763 ± 0.36 s^-1^) and Klp98A^Δ6^ (*k*_cat_= 2.028 ± 0.21 s^-1^, Fig. 3c). Importantly, the apparent Km for microtubules shows no significant differences between the wild-type and the Δ6 mutant (*K*_M_ = 0.486 ± 0.122 µM versus 0.505 ± 0.211 µM, respectively, Fig. 3c), which is consistent with the lack of effect of the mutation on the microtubule binding affinity in both our microtubule co-pelleting assays and motility experiments (Fig. 2). Altogether, these data suggest that the reduction in ATPase activity is not due to a lack of interaction with the microtubules but rather to a dysfunction in the conformational changes required for ATP binding, its cleavage, or the release of the products of hydrolysis.

**Figure 3.**
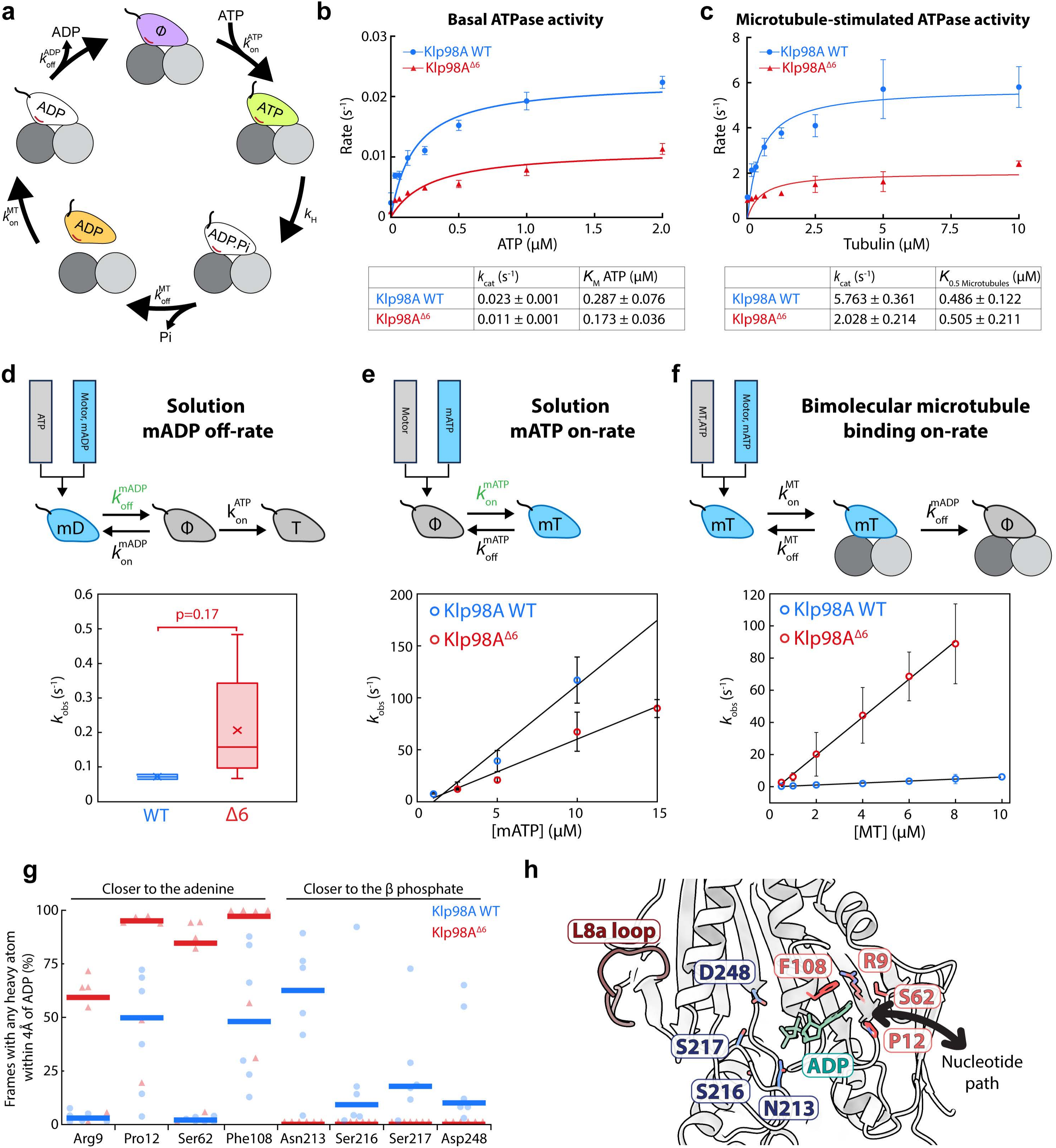
Klp98A^Δ6^ has increased ADP release kinetics. (a) Simplified kinesin ATPase cycle. The cycle starts with the motor domain strongly bound to microtubules in the nucleotide-free state (ϕ, purple). ATP then binds to the motor domain (ATP state, green) and is hydrolysed to ADP.Pi, triggering the neck linker docking. With the release of the Pi, the motor domain detaches from the microtubule (ADP state, orange) and is free to find a new binding site on the microtubule, triggering ADP release. Note that in dimeric kinesins, a tight coordination between the two heads via the neck linker is necessary in order to generate movement along the microtubule. (b,c) ATPase activity of the indicated Klp98A monomeric motor domain variants in the absence (b) or presence (c) of microtubules. Note that both the basal and the microtubule-stimulated ATPase activities of Klp98A are lower in Klp98A^Δ6^ compared to wild-type. (d-f) Transient kinetics analysis of the Klp98A and Klp98A^Δ6^ motor domains. Wild-type or Δ6 monomeric Klp98A motor domains were assayed for their solution mADP off-rate (d), solution mATP on-rate (e) and bimolecular microtubule binding on-rate (f). Note the pronounced effect of the Δ6 mutation on the ADP release kinetics.

To identify the specific transitions in the Klp98A mechanochemical cycle affected by the Δ6 mutation, we next performed stopped-flow kinetic assays (see methods). We first focused on the nucleotide binding characteristics of the motor domain in the absence of microtubules (Figs. 3d,e). ADP release measurements revealed that the rate of ADP release in the absence of microtubules is faster for the Δ6 mutant compared to the wild-type (0.2 s^-1^ versus 0.08 s^-1^, Fig. 3d), indicating that the mutation destabilizes the ADP-bound state. Similarly, ATP binding measurements revealed that the ATP binding rate is slightly greater for the wild-type than the Δ6 mutant (12.4 ± 1.5 µM.s^-1^ versus 6.3 ± 0.6 µM.s^-1^, respectively, Fig. 3e). This suggests that the mutation disfavours ATP binding while favouring ADP release, thereby influencing the rearrangement of the nucleotide pocket in a way that favours nucleotide release.

To assess the impact of the Δ6 mutation on microtubule binding, we mixed the motor domain containing bound mant-ADP against increasing concentrations of microtubules. In this case the binding of the motor domain to the microtubule triggers rapid mant-ADP release, and the microtubule dependence of the fall in fluorescence reports the bimolecular on-rate for microtubule binding (Fig. 3f). Interestingly, we found that the Δ6 mutant had a nearly 20-fold faster microtubule on-rate constant compared to the wild type (k_on_ = 11.7 µM^-1^s^-1^ versus k_on_ = 0.61 µM^-1^s^-1^, respectively). At saturating microtubule concentrations, this assay measures the microtubule-stimulated mant-ADP off-rate, but because neither curve reached saturation we were unable to constrain this parameter. However, at the highest microtubule concentrations tested, k_obs_ was considerably faster for the mutant than wild-type, consistent with the mutant having a much faster microtubule-stimulated ADP release rate along with its faster microtubule on-rate.

To further investigate how the Δ6 mutation impacts the ADP release rate, we carried out molecular dynamics simulations of MT-bound Klp98A containing a bound ADP (see methods). In good agreement with these transient kinetics results, the simulations indicated that ADP is destabilized in Klp98A Δ6 compared to the *wild-type*. Asn213, Ser216 and Ser217, which belong to the highly conserved NXXSSR motif found in Switch-1, as well as Asp248 in Switch-2 are critical for binding of Mg^2+^ and the nucleotide^20^. These residues lie deep inside the nucleotide pocket and formed fewer hydrogen bonds with the phosphate groups of ADP in the mutant compared to the WT. On the other hand, Arg9 and Pro12 from the conserved RXRP motif in the pre-α0 region, together with Ser62 and Phe108, which line the exit tunnel, formed more hydrogen bonds with the adenine base in the mutant (Figs. 3g,h and Methods). Given that our motility experiments (Fig. 2) demonstrated that the motor is essentially immobile, the dramatic increase of the ADP release rate of Klp98A^Δ6^ is not associated with a faster microtubule stepping rate. This suggests instead that the Δ6 mutation leads to the population of a stably MT-bound and nucleotide-free Klp98A, which can bind ATP and hydrolyse ATP in a manner that does not result in productive stepping of the motor. In other words, our data suggest a scenario where Klp98A^Δ6^ motors display fast ADP release, but also slow ATP binding, and critically ATP binding to Klp98A^Δ6^ motors may not be accompanied with the timely conformational change usually coupled to ATP binding that is required for neck linker docking and is necessary for the motor to walk. This suggests an essential role of the β5-L8 region in the mechanical coupling between the nucleotide pocket, the microtubule binding the interface and the neck linker that normally work together to produce ATP-driven stepping along the microtubule.

### Klp98A structures reveal the key role of L168 in stabilizing the L8 loop to mechanically couple MT binding and ATP hydrolysis

Altogether, our results are consistent with a model where Δ6 motors are unaffected in their binding to microtubules but are dramatically affected in their ability to bind and retain nucleotides, as well as in the coupling between nucleotide hydrolysis and motor stepping. The reason for these effects is particularly enigmatic since, as noted before, the site of the Δ6 mutation is near the microtubule binding site, which is far from the nucleotide binding pocket. To gain molecular insights into these puzzling observations, we determined and compared the structure of the Klp98A motor in three conformations: a crystal structure of the monomeric motor domain in ADP state at 2.1 Å resolution (Fig. 4a), a Cryo-EM structure of the nucleotide-free (NF), microtubule-bound motor domain at 2.79 Å resolution (Fig. 4b), and a Cryo-EM structure of the AMPPNP and microtubule-bound motor domain at 2.64 Å resolution (Fig. 4c, see also methods and Supplementary tables 1 and 2 and Figure S3 for processing details and refinement statistics).

**Figure 4.**
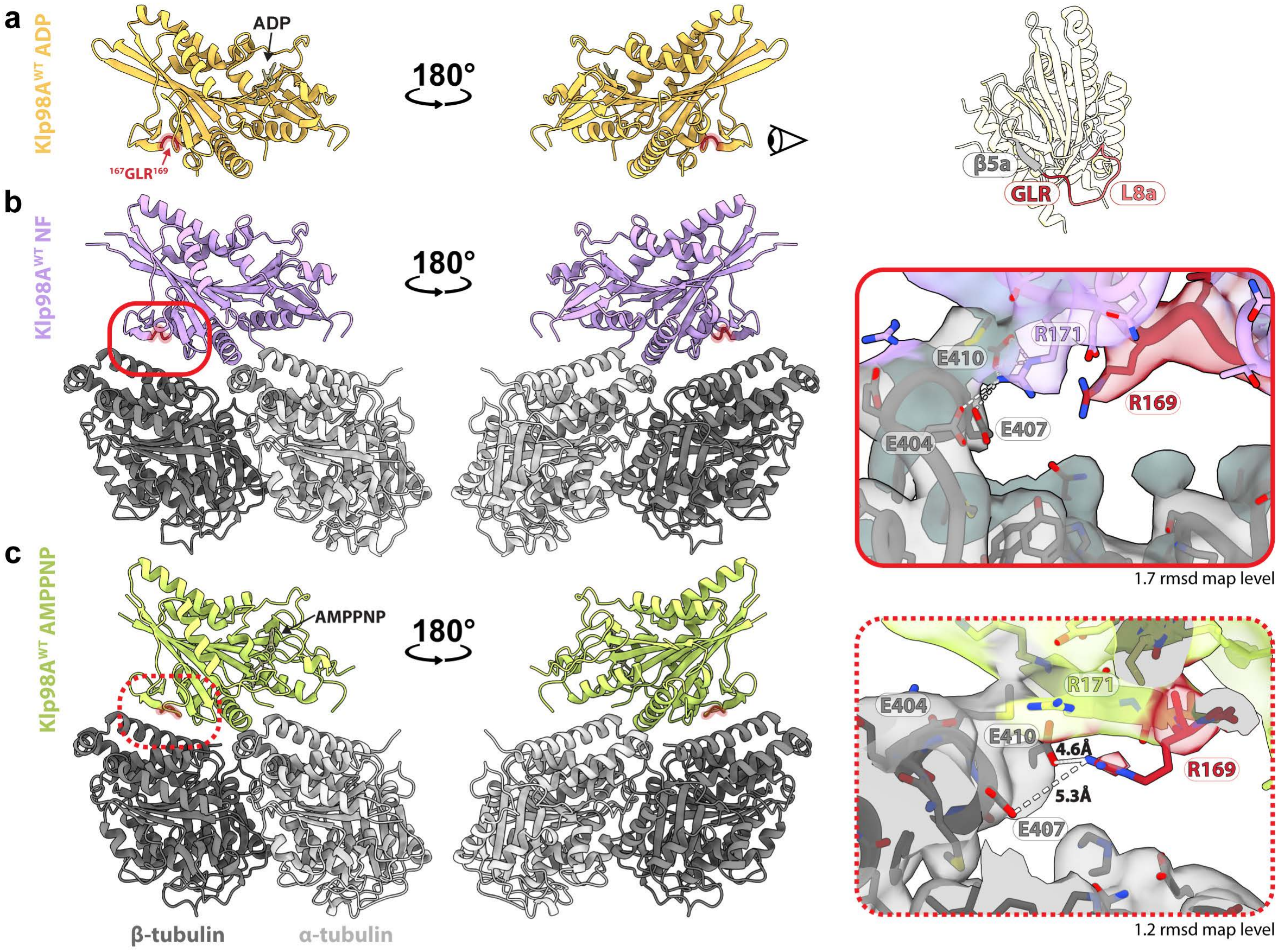
Atomic models of Klp98A along the motor cycle. Overall views of the Klp98A motor domain. Each panel shows two views of the atomic models (cartoon representation), rotated 180° relative to each other. (a) ADP state (Klp98A-ADP), (b) Nucleotide-free state (MT-Klp98A-NF) and (c) ATP-like state (MT-Klp98A-AMPPNP). Insets on the right highlight the L8a-β5a region, including the ^167^GLR^169^ sequence (in red). In the nucleotide-free state (b, magenta), the high-quality map signal allows unambiguous placement and orientation of the R169 sidechain, which is directed away and positioned too far from the microtubule for interaction. In contrast, in the AMPPNP-bound state (c, green) the R169 cannot be confidently placed, even at lower rmsd map contour levels. The absence of map signal between R169 and E407/E410 suggests that this arginine does not participate in a strong or stable interaction with the microtubule. By contrast, R171 strongly interacts with E404, supported by clear map signal between the two residues. Hydrogen bonds are shown (white dotted lines) when donor and acceptor groups are within 4.5 Å. RMSD levels shown as calculated by Coot. See Supplementary Tables 1 and 2 for model and refinement statistics.

All structures confirmed that the Klp98A motor domain adopts a fold like other kinesin motors, with the characteristic conformational changes induced by nucleotide/microtubule binding (Figs. 4a-c). These structures show that the overall organisation of the Klp98A motor domain is similar compared to other kinesins, in particular to the human kinesin-3 KIF1A for which structures in the same states are available (RMSD = 0.523 Å for 243 Cα atoms for the ADP state [PDB 1I5S, ref.^21^], RMSD = 0.754 Å for 275 Cα atoms for the NF state [PDB 8UTS, ref.^22^], and RMSD = 1.576 Å for 293 Cα atoms for the AMPPNP state bound to MT [PDB 8UTQ], ref.^12^). This structural analysis further revealed that, as expected, the residues mutated in Klp98A^Δ6^ map to the L8a loop and to the beginning of the β5a sheet (see red-coloured stretch in Figs. 4a-c). Critically, our microtubule-bound structures provided a molecular explanation to why Klp98A^Δ6^ mutants have similar binding affinities for microtubules compared to wild-type, which we consistently found in all our in vitro experiments (Fig. 2): in the *wild-type* motor, the arginine deleted in the Δ6 motor, R169, is too far from the microtubule lattice to make strong interactions that would regulate microtubule affinity. Indeed, while in the NF structure there is clear signal for the R169, the side chain is located 8 Å from the E407 residue in β-tubulin, which is too far to make a salt bridge. In the AMPPNP structure the two residues can appear in close proximity (3.3 Å of distance between R169 and E407); however, the low confidence signal suggests that the occupancy for the R169 in that position is very low and likewise unlikely to regulate microtubule affinity. But then why does Klp98A^Δ6^ display strong uncoupling between ATP hydrolysis and motor stepping?

To shed light onto the mechanical consequences of the Δ6 deletion, we focused on the L8a loop in more detail (Fig. 5a). This loop was found to be very flexible, adopting different conformations in all of our experimentally determined structures of *wild-type* Klp98A (see Fig. S3c for the drop in resolution in the loop, highlighting the flexibility even within the same nucleotide state). Since we could not experimentally determine a structure of the Klp98A^Δ6^ motor domain, we generated a model of this domain using AlphaFold 3^23^ (Fig. 5b, red). As a first step, we verified that AlphaFold 3 is able to accurately predict the structure of *wild-type* Klp98A. Impressively, we found an RMSD of 0.671 Å between the experimentally determined AMPPNP structure and the AlphaFold3 model for the whole motor domain (299 Cα atoms), and RMSD= 0.495 Å for L8 and surrounding area from S146 to Q185 (33 Cα atoms, see also Fig. 5b light blue versus green ribbons). This also validates our molecular dynamics results as they were relying on the same AlphaFold 3 models.

**Figure 5.**
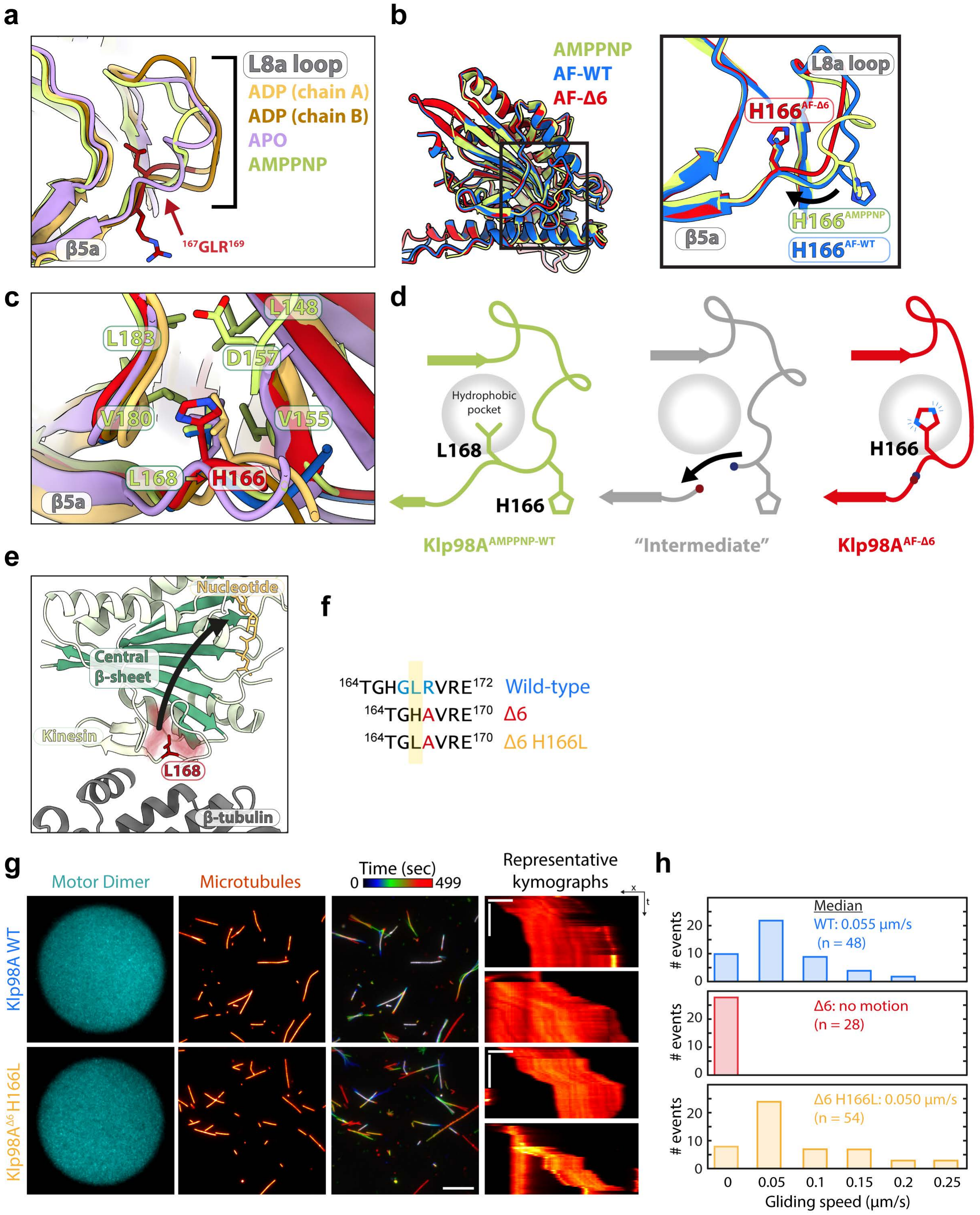
L168 stabilizes the L8 loop to mechanically couple MT binding and ATP hydrolysis. (a) Detail of the L8a loop region in all structures experimentally determined in this study showing the side chain placement for the GLR motif that is deleted in Klp98A^Δ6^. Note the position of the Leucine 168 oriented towards the interior of the structure. (b) AlphaFold3 models of *wild-type* Klp98A and Klp98A^Δ6^. AlphaFold3 likely models Klp98A accurately given the very good confidence scores (with pLDDT=88.1, pTM=0.83) and the agreement between the w*ild-type* Klp98A model and our experimentally determined AMPPNP structure (RMSD = 0.671 for 299 atoms) for the whole motor domain, 0.495 (33 atoms) for the L8 and surrounding areas (S146 to Q185). Inset: detail of the L8 loop in *wild-type* Klp98A and Klp98A^Δ6^ AlphaFold models. Note that in Klp98A^Δ6^, Histidine 166 is shifted into a pocket occupied by L168 in *wild-type* Klp98A. (c) Closeup of the L168 pocket in all structures (experimental and AlphaFold3) using the colour coding as in a and b. Note that the L168 pocket in *wild-type* Klp98A is hydrophobic. (d) Cartoon depicting the proposed model of the molecular consequences of the Δ6 deletion. The deletion removes L168 from the hydrophobic pocket, and due to the shortened length of L8, leads H166 to replace it. This would propagate a long-range rearrangement to the catalytic core, and thereby uncouple nucleotide exchange from the conformational transitions that support stepping (e). (f-h) Experimental validation of the proposed role of L168 in stabilizing the L8 loop via its anchoring into the hydrophobic pocket. (f) Alignment of *wild-type* Klp98A, Klp98A^Δ6^ and Klp98A^Δ6^ H166L. Note that Klp98A^Δ6^ H166L swaps the destabilizing Histidine by a Leucine, as in *wild-type*. (g) Gliding assay of dimeric, GFP tagged *wild-type* and Δ6-H166L Klp98A motors as in Fig. 2d (see also Supplementary Movie 4 and kymographs displayed in the far-right panels). A time projection with a Rainbow LUT is shown, where any moving microtubules will appear in various shades of colours, while stationary microtubules would appear white. Note that both *wild-type* and Δ6-H166L Klp98A motors induce microtubules gliding onto the micropattern, contrary to Klp98A^Δ6^ (Fig. 2e). Scale bars: 5 µm and 2 µm/100 s (kymographs). (h) Quantification of the gliding speed of microtubules in the experiment shown in (g). Klp98A^Δ6^ motors show a complete absence of motility in this assay, contrary to *wild-type* and Δ6-H166L Klp98A motors, which move microtubules at similar speeds.

Overall, this Klp98A^Δ6^ model shows a fold very similar to the wild-type Klp98A motor domain (Fig. 5b, left hand side). However, we noticed that when the L8a loop is stretched to accommodate the 2-residue deletion of the Δ6 mutation, this induced the movement of Histidine 166 (compare the positions of H166 in the Klp98A^Δ6^ model in red versus *wild type* in green and blue in Fig. 5b inset). As a result of this movement, H166 is repositioned into a hydrophobic pocket normally occupied by Leucine 168 in the *wild type* (Figs. 5c,d). Because Histidine would be dramatically less favourable than a Leucine in such a hydrophobic pocket, this region could be destabilized in the Klp98A^Δ6^ mutant. As this hydrophobic pocket includes residues that are part of the central beta-sheet, this destabilization could perturb the rearrangements required for nucleotide coordination. The central beta-sheet rearrangements are indeed directly linked to the open/closed transitions of the nucleotide binding site that control nucleotide binding and release. Thus, this mismatch within the hydrophobic pocket of Klp98A^Δ6^ likely disrupts the way in which the MT-binding interface and nucleotide-binding site couple their rearrangements during the motor cycle. This destabilization could perturb the neighbouring kinesin central beta-sheet and potentially induce uncoupling within the motor domain. Either the beta-sheet itself or the connected elements are indeed required to favour long-range rearrangements to the catalytic core and thereby couple ATP binding to conformational transitions that support stepping (Fig. 5e). Consistent with the anchoring provided by L168 within the L8 loop being functionally relevant, the presence of a Leucine at this position is remarkably conserved, not only amongst Kinesin-3s, but also in Kinesin-1 for instance (see Fig. 1a and Fig. S1a, residue labelled in green).

To test the hypothesis that the lack of motility of Klp98A^Δ6^ results from the destabilizing relocalization of Histidine 166 into a hydrophobic pocket and the loss of anchoring of the L8 loop, we designed an additional mutation in Klp98A^Δ6^, Klp98A^Δ6^ H166L, where the histidine is mutated into a leucine in order to compensate for the effects of the Δ6 deletion (Fig. 5f). We then expressed and purified the dimeric version of this Klp98A^Δ6^ H166L mutant as before (see Fig. S2). Remarkably, we found that the H166L mutation fully rescues the ability of Klp98A^Δ6^ to move microtubules in a gliding assay with dimeric motors (Fig. 5g, quantified in 5h, see also Supplementary Movie 4). Altogether, this suggests a critical role of the conserved Histidine 166 in stabilizing L8a, which is in turn critical for the mechanical coupling between microtubule binding and nucleotide hydrolysis.

## Conclusion/Discussion

Here, we unravelled the key role of loop L8a for kinesin-3 function by dissecting down to the molecular level the reason why *Klp98A^Δ6^* flies have a striking amorph phenotype in adults while they harbour only a modest two-residue deletion and one amino-acid substitution at the protein level in a region thought to be involved in microtubule binding. Specifically, we found that Sara endosomes, which are selectively moved by Klp98A^3^, display a complete lack of motility in Klp98A^Δ6^ animals, leading to cell-fate determination phenotypes (Fig. 1). Down to the single molecule scale, we found that purified Klp98A^Δ6^ motors display affinity for microtubules virtually identical to their *wild-type* counterparts yet were incapable of motility (Fig. 2). Importantly, Klp98A^Δ6^ motors were found to exhibit defects in their ability to bind and retain nucleotides, in particular a dramatically increased rate in the microtubule-stimulated ADP release (Fig. 3). To explain why a mutation close to the microtubule binding site could have a long-range effect in the nucleotide binding pocket, we determined structures of *wild type* Klp98A in three different states of the mechanochemical cycle (Fig. 4). This explained molecularly why Klp98A^Δ6^ retains its affinity for microtubules: the deleted residues are in fact not in contact with the microtubule substrate in the *wild-type* motor (Fig. 4). These new structures also suggested that in Klp98A^Δ6^ L8 is destabilized due to the relocalization of Histidine 166 into a hydrophobic pocket, a position normally occupied in *wild-type* by a highly conserved leucine. We experimentally verified this hypothesis by showing that the Δ6 mutant is rescued by a compensatory H166L mutation that brings back the missing leucine in the pocket (Fig. 5).

Altogether, this work highlights the key role of L8 as an allosteric control point in the mechanochemical cycle of kinesin-3 motors. Our findings underscore the essential function of this loop plays in providing an anchor via Leucine 168 to efficiently couple the microtubule and nucleotide binding sites. Mechanistically, it is likely that increasing the stability of L8 via L168-anchoring induces the correct stabilization of the kinesin central β-sheet, a core feature of the motor domain responsible for the mechanochemical coupling of the kinesin’s nucleotide pocket and the rest of the motor domain. Indeed, it has been proposed that microtubule binding by the motor domain induces a twist in the kinesin central β-sheet that triggers ADP release^24–27^. Critically, the L168 hydrophobic pocket is positioned between the microtubule-binding surface and the central β-sheet (Fig. 5e). Consistent with this positioning, our results suggest that perturbation of the rearrangements of the central β-sheet by destabilising the conserved L168 hydrophobic pocket greatly affects the sequential nucleotide binding and critically the release of the resulting ADP, thus preventing the productive stepping of the kinesin. Indeed, in the Δ6 mutant, there is fast ADP release upon microtubule binding, and an effective decrease in ATP binding in the nucleotide pocket of the kinesin whilst the motor is bound to microtubules, and therefore no stroke and thus no motility. It is noteworthy to realise that while the sequence of L8 can be variable, its structure must be flexible and long enough to allow for the correct coupling between microtubule binding and catalytic core, and the buried leucine 168 seems important to do so. A prior study reported that the conserved L168 in L8 (L153 in human KHC) is thermolysin-sensitive in the ADP state but protected in the AMPPNP state in the absence of microtubules^28^, indicating nucleotide-dependent changes in the local environment of L8. While we do not observe a difference in this region in the ADP vs the AMPPNP states, probably because of the presence of microtubules in the AMPPNP structure, both the proteolysis data and our results are consistent with a functional/allosteric coupling between the L8/β5 region and nucleotide exchange.

Our results also highlight that from an evolutionary perspective, it is not trivial to make a motor walk faster as all aspects of the motor cycle must be finely tuned and coordinated. It is tempting to speculate that, during evolution, different kinesins (i.e., fast kinesins vs slow kinesins) will have fine-tuned all the steps in the cycle to their walking mechanisms, where the steps in the ATPase cycle occur at the same time-scale as the conformational changes they drive^29^. Thus, increasing the speed at which one of the steps is performed, like ADP release, does not result in a kinesin walking faster. In Klp98A^Δ6^, ADP is released too quickly possibly due to the mutation favouring a conformation of the motor deprived of nucleotide and thus the slowing of ATP binding and neck linker movement result in loss of motility. The increase in the dynamics within the motor domain reduces the coupling between the MT and the nucleotide binding loops, preventing efficient nucleotide induced conformational changes usually coupled with neck linker rearrangements.

Finally, this work highlights the power of genetics and of dissecting down to the molecular level why established mutants have the phenotype they have to unravel new details about the relationship between protein structure and function. Here, we uncovered the previously underestimated role of Leucine 168 by studying a mutant in a very conserved region of kinesins, but in the Klp98A motor that is both non-essential, meaning we have living animals to study, and with an established activity assay, the motility of Sara endosomes in SOP cells in our case. It is tempting to speculate that while L168 is very well conserved amongst essential kinesins, it was not found in genetic studies due to its deleterious nature (in other words, all the individuals are dead). This further highlights the importance of studying mutations in non-essential kinesins to provide new molecular insights into the whole kinesin family.

## Materials and Methods

### Fly strains

Stocks used in this study include *Ase>GFP-Pon^LD^ (ref.^3^)*, *Ase>mCherry-Pon^LD^ (ref.^3^)*, *pnr>Gal4* (Bloomington #3039), *UAS>NeuralizedRNAi (VDRC #108239).* The three Klp98A mutants used in this study, *Klp98A^Δ6^, Klp98A ^Δ8^* and *Klp98A^Δ47^* were previously isolated and characterized (see ref.^3^): *Klp98A^Δ47^* is a null allele generated by homologous recombination; *Klp98A^Δ6^* is a G to C substitution at position 500 of the coding sequence of Klp98A (CG5658-PA) followed by a six nucleotide deletion; *Klp98A^Δ8^* is a deletion of eight nucleotides at position 501, leading to a frameshift starting at amino acid 168 and causing a stop codon after amino acid 186 (see Fig. S1a). The genotypes of all recombined stocks were always confirmed by PCR. To generate the desired genotypes and remove balancers, all experiments were performed on F1 of crosses at 25°C. Embryos were laid at 25°C then shifted to 29°C after two days for imaging of adults, or, alternatively, for SOP imaging, larvae were shifted to 16°C until puparium formation then shifted to 25°C.

*Klp98A^[Δ6]^-GFP* knock in was generated by CRISPR gene editing using the exact method and plasmids we previously used to generate *Klp98A-GFP* knock in (extensively detailed in ref. ^30^), but in the *Klp98A^[Δ6]^* background rather than *wild type*. This is possible because the *Klp98A^[Δ6]^* deletion lies far away from the 3’ extremity of the gene, which is where the GFP is inserted. Gene editing was confirmed by PCR.

The GFP signal *Klp98A^[Δ6]^-GFP* displays the characteristic endosomal signal we previously reported for endogenous Klp98A*^3^*, and colocalizes with iDelta^20^ as expected (Fig. 1g), suggesting it is a *bona fide Klp98A^[Δ6]^* reporter.

## Detailed fly genotypes

**Fig. 1c**:

*pnr control: w^1118^;; pnr> Gal4* (29°C)

*pnr>Neur^RNAi^ Klp98A^Δ47/+^: w^1118^; UAS>Neur^RNAi^/+; pnr>Gal4 UAS>DsRed Klp98A^Δ47^/ TM6B (29°C)*

*pnr>Neur^RNAi^ Klp98A^Δ47/Δ8^: w^1118^; UAS>Neur^RNAi^/+; pnr>Gal4 UAS>DsRed Klp98A^Δ47^/ Klp98A^Δ8^ (29°C)*

*pnr>Neur^RNAi^ Klp98A^Δ47/Δ6^: w^1118^; UAS>Neur^RNAi^/+; pnr>Gal4 UAS>DsRed Klp98A^Δ47^/ Klp98A^Δ6^(29°C)* **Fig. 1d-e**:

*Klp98A^Δ47/+^*: *w^1118^; Ase > GFP-Pon^LD^/+; Klp98A^Δ47/+^ (25°C). Klp98A^Δ47/Δ6^*: *w^1118^; Ase > GFP-Pon^LD^/+; Klp98A ^Δ47^/Klp98A ^Δ6^ (25°C)*.

## Fig. 1f

*Klp98A^Δ47/+^*: *w^1118^; Ase > GFP-Pon^LD^/+; Klp98A^Δ47/+^ (25°C)*.

*Klp98A^Δ47/Δ6^*: *w^1118^; Ase > GFP-Pon^LD^/+; Klp98A Δ47/Klp98A ^Δ6^ (25°C)*.

## Fig. 1g

*w^1118^; Ase > mCherry-Pon^LD^/+; Klp98A ^Δ8^/Klp98A^Δ6^-GFP (25°C)*.

### Fly notum live imaging and Delta antibody uptake

Imaging of dividing Sensory Organ Precursor (SOP) cells was performed as described previously ^17^. Briefly, pupae were selected 16 hr (25°C) after puparium formation and dissected to isolate the notum in Clone 8 medium [Shields and Sang M3 insect medium supplemented with 2% Fetal Bovine Serum (Gibco #10270106; Heat-inactivated for 1 hr at 70°C), 2.5% Fly extract (#1645670, DGRC), 0.5 µg ml^-1^ Insulin (Sigma) and 1% Penicillin/Streptomycin (Gibco #15140122)]. Sara endosomes were then specifically labelled using a pulse-chase strategy with fluorescently labelled monoclonal Notch-ligand Delta antibodies^3^. Specifically, nota were incubated with antibodies at 3.4 µg ml^-1^ in Clone 8 medium for 5 min, washed twice in Clone 8 medium and then embedded into a fibrinogen clot onto an imaging dish (FluoroDish, FD35-100) to diminish tissue movements during fast three-dimensional image acquisition (see ref. ^17^ for details). Live imaging was performed at 25°C using the SDC microscope described below, and movies were taken within a 10–40 min chase window to ensure specific detection of early (Sara) endosomes (referred to as iDelta^20^).

Fluorescent monoclonal anti-Delta antibodies were prepared as follows. Hybridoma cells (C594.9B, Developmental Studies Hybridoma Bank) were grown in CELLine devices (WHEATON, cat. no. WCL 1000-3) using RPMI medium supplemented with 10% ultra-low IgG Fetal Bovine Serum and 1% Penicillin/Streptomycin (all Gibco). Hybridoma culture supernatant was then incubated with Protein G resin overnight, and the resin was then extensively washed with 200 mL XB buffer (20 mM HEPES, 150 mM KCl, 1 mM CaCl_2,_ pH 7.4) in a column. Elution of the antibody from the resin was achieved by the addition of 0.1 M Glycine pH 2.8, having droplets fall into eppendorfs containing 1 M Tris, pH 8, to neutralise the acidic pH immediately. Purified antibodies were then dialysed against PBS twice, concentrated to 1.2 mg ml^-1^ (Amicon Ultra-4 10 kD MWCO, Millipore) and labelled with NHS-ATTO 647N (Sigma, #18373-1MG-F) or NHS-ATTO 565 (Sigma, #72464-1MG-F). For labelling, the antibody was incubated in a 6-fold molar excess of dye in the dark for 45 min at RT with rocking. Unbound dye was then removed by using Zeba Spin desalting columns (ThermoFisher Scientific) equilibrated in PBS. Labelled antibody was then diluted to 0.25 mg ml^-1^, aliquoted, flash-frozen in liquid N_2_ and stored at −80°C.

### Scanning Electron Microscopy (SEM)

Flies were euthanized by exposure to diethyl ether for 20 minutes, then mounted on SEM holders using double-sided carbon tape (Electron Microscopy Sciences) and subsequently processed with a gold sputter coater (JFC-1200, JEOL). Imaging was performed using a JEOL JSM-6510LV scanning electron microscope operating in high vacuum mode (working distance of 10 mm, acceleration 10 kV).

### Plasmids

For crystallisation, CryoEM, ATPase activity and mant-ATP binding assays, a construct comprising the first 377 residues of Klp98A (CG5658-PA), which corresponds to the motor domain, was codon optimised for *Escherichia coli* as well as to minimize mRNA structures^31^ and synthesised by Twist Bioscience (San Francisco, CA). An analogous fragment was generated for Klp98A^Δ6^ and for Klp98A^Δ6^ H166L. The resulting fragments were then cloned into a modified pET28 plasmid for bacterial expression, which tags Klp98A with a C-terminal (His)_6_ tag. This construct is referred to as Klp98A-[1-377] for simplicity.

For microtubule gliding and single particle assays, a fusion comprising the first 400 residues of Klp98A (or Klp98A^Δ6^) followed by its residues 1103-1265, was similarly codon optimized and synthesized. This construct corresponds to the motor domain, the endogenous dimerization sequence of Klp98A followed by the C-terminal part of the kinesin comprising a flexible linker and the lipid binding PX domain. The resulting fragments were subcloned into pACEBac1 FA for baculovirus expression, which brings a C-terminal EGFP followed by a protein C epitope tag (EDQVDPRLIDG). This construct is referred to as Klp98A-[1-400]-PX-GFP for simplicity.

These fragments were designed by analogy with the extensive work by Soppina and colleagues (ref. ^32^), on Kif16B, the human homolog of Klp98A, who demonstrated that Kif16B-[1-400] is dimeric and processive, while Kif16B-[1-377] is monomeric and not processive, findings which we reproduced with Klp98A fragments (this paper: see Fig. 2 and data not shown).

### Baculovirus-induced protein expression

To generate bacmids, pACEBac1 vectors were transformed into DH10EMBacY competent cells and left to recover overnight at 37°C with shaking. They were then spread onto agar plates containing 10 µg ml^-1^ Kanamycin, 10 µg ml^-1^ Gentamycin, 10 µg ml^-1^ Tetracycline, 100 µg ml^-1^ Bluo-Gal and 40 µg ml^-1^ Isopropyl β-d-1-thiogalactopyranoside (IPTG). Integration of the vector into the baculoviral genome occurs via Tn7 transposition and disrupts the LacZ gene, which serves as a marker for recombination. These plates were incubated at 37°C overnight and then transferred to 4°C for > 24 hours for the pigment to develop. White colonies were grown overnight in 2 mL of LB supplemented with 50 µg ml^-1^ Kanamycin, 7 µg ml^-1^ Gentamycin and 10 µg ml^-1^ Tetracycline. Cultures were pelleted by centrifuging at 18,000 x *g* for 10 min and stored at −20°C until ready for use. Preparation of Bacmid DNA was carried out according to the MultiBac protocol ^33^.

To generate baculovirus, Sf9 cells (Oxford Expression Technologies Ltd., Cat No. 600100) were seeded at 1 x 10^6^ cells/well in a 6-well plate in a total volume of 3 mL Insect-XPRESS Protein-Free Insect Medium with L-glutamine (Cat. No. BE12-730Q, Lonza). Bacmid DNA was transfected into cells using FuGene HD Transfection Reagent (Cat. no. E2311, Promega) according to the manufacturer’s instructions. Cells were incubated at 27°C for 7 days, without shaking, and the resulting V0 viral stock was then harvested by collecting the supernatant. The V1 viral stock was prepared by infecting a 50 mL suspension culture of Sf9 cells at 1 x 10^6^ cells/mL with all the V0 collected and incubating at 27°C with shaking at 140 rpm. It was harvested 24 hrs after proliferation arrest by centrifugation at 2000 rpm for 10 min. The V1-containing supernatant was collected, supplemented with 10% heat-inactivated fetal bovine serum (Cat. no. 10270106, Gibco), sterile filtered and stored at 4°C in the dark.

For protein expression of Klp98A-[1-400]-PX-GFP and Klp98A^Δ6^-[1-400]-PX-GFP, Sf9 cells were prepared in Erlenmeyer shaker flasks by seeding at 0.75 x 10^6^ cells/ mL in a total volume of 500 mL Insect-XPRESS Protein-Free Insect Medium with L-glutamine (Cat. No. BE12-730Q, Lonza). Cells were incubated at 27°C with shaking. Once at a density of 1.5 x 10^6^ cells/ mL, the cells were infected with V1 at a ratio of 1:100 (v/v). They were then harvested 24 hrs after growth arrest and pelleted by centrifugation at 2000 rpm for 10 min. The pellet was washed in XB buffer (20 mM HEPES, 150 mM KCl, 1 mM CaCl_2_, pH 7.4) and stored at −80°C.

### Bacterial cell protein expression

For bacterial protein expression of Klp98A-[1-377], Klp98A^Δ6^-[1-377] and Klp98A^Δ6^-[1-377]-H166L, the relevant plasmids were transformed into competent BL21(DE3) E. coli (New England BioLabs). An overnight 20 mL preculture in LB-medium supplemented with Kanamycin was prepared, then diluted into 1 L of Kanamycin-supplemented 2xTY medium. This main culture was grown at 37°C until an OD600 of between 0.6-1.0 was reached, and then induced with 1 mM IPTG and grown at 20°C overnight. Cells were collected by centrifugation, flash-frozen in liquid N_2_ and stored at –20°C.

### Protein purification

All protein purification steps were performed at 4°C. Purity of all proteins used in this study can be assessed on the Coomassie-stained SDS-PAGE gels presented in Fig. S2a.

For purification of PC-tagged Klp98A-[1-400]-PX-GFP (*wild-type,* Δ6 and Δ6 H166L variants), insect cell pellets were thawed and resuspended in 3 mL lysis buffer [20 mM HEPES, 300 mM KCl, 1 mM CaCl_2_, 2 mM MgCl_2_, 20% glycerol, 0.1 mM ATP, 50 mM Arginine, 50 mM K-Glutamate, pH 7.7] supplemented with a protease inhibitor cocktail (1 mM Benzamide, 20 µg.ml^-1^ Chymostatin, 10 µg.ml^-1^ Aprotinin, 1 µM Leupeptin, 1 mM Pefabloc, 0.5 mM phenylmethylsulfonyl fluoride (PMSF)). Cells were lysed by douncing, and the lysate was rocked for 20 min at 4°C to depolymerise microtubules. Lysate was cleared by centrifugation at 20,000 x *g* for 20 min, then incubated with 50 µL of pre-equilibrated Protein C affinity resin (Roche) for 3 hrs with rocking. The resin was then washed with 1 mL of WASH1 [20 mM HEPES, 300 mM KCl, 1 mM CaCl_2_, 2 mM MgCl_2_, 20% glycerol, 0.1 mM ATP, 50 mM Arginine, 50 mM K-Glutamate, pH 7.7], followed by 1 mL of WASH2 [20 mM HEPES, 300 mM KCl, 1 mM CaCl_2_, 2 mM MgCl_2_, 20% glycerol, 0.02 mM ATP, 50 mM Arginine, 50 mM K-Glutamate, pH 7.7], then 1 mL of WASH3 [20 mM HEPES, 300 mM KCl, 2 mM MgCl_2_, 20% glycerol, 0.02 mM ATP, 50 mM Arginine, 50 mM K-Glutamate, pH 7.7]. Klp98A-[1-400]-GFP-PC was eluted in 50 µL of elution buffer [20 mM HEPES, 300 mM KCl, 2 mM MgCl_2_, 20% glycerol, 0.02 mM ATP, 50 mM Arginine, 50 mM K-Glutamate, 5 mM EGTA, pH 7.7]. The eluted protein was always used fresh within two days of purification.

For purification of His-tagged Klp98A-[1-377] (*wild-type,* Δ6 and Δ6 H166L variants), cells were first thawed into 20 mL resuspension buffer [50 mM HEPES, 500 mM NaCl, 5 mM MgCl_2_, 2 mM TCEP, 40 mM imidazole, 5% Glycerol, pH 7.5] supplemented with Complete EDTA-free antiprotease cocktail (Roche). Bacteria were lysed by sonication (three times for 3 min, 40%) and then clarified by centrifugation at 60,000 x *g* for 30 min using a JA 25.50 rotor (Beckman). The supernatant was loaded onto a 5 mL Ni-charged His-trap FF column (GE Life Sciences) pre-equilibrated with buffer A [20 mM HEPES, 300 mM NaCl, 5 mM MgCl_2_, 40 mM imidazole, pH 7.5]. Klp98A-[1-377] was eluted with 20 column volumes of buffer C [20 mM HEPES, 300 mM NaCl, 5 mM MgCl_2_, 500 mM imidazole, pH 7.5], and collected in fractions of 5 mL. The fractions containing protein were concentrated (Vivaspin 20 centrifugal concentrator) to approximately 5 mL and further purified by gel filtration on a Superdex S200 16/600 (GE Life Sciences) column pre-equilibrated with buffer D [20 mM HEPES, 150 mM NaCl, 5 mM MgCl_2_, 1 mM TCEP, pH 7.5]. The resulting 1 mL fractions were analysed by SDS-PAGE, and those containing protein were re-concentrated to between 10-15 mg.ml^−1^, aliquoted, flash-frozen in liquid N_2_ and stored at –80°C.

### Microtubule biochemistry

Microtubule pelleting assays using monomeric Klp98A-[1-377] variants were performed using taxol-stabilised microtubules while *in vitro* motility assays and microtubule gliding assays were carried out using GMPCPP-stabilised, rhodamine labelled microtubules.

To generate taxol-stabilised microtubules, porcine brain tubulin (#T240, Cytoskeleton) was resuspended in BRB80 buffer (80 mM K-Pipes, 1 mM MgCl_2_, 1 mM EGTA, pH 6.8) at 4 mg.ml^-1^ and then centrifuged for 15 min at 78,000 x *g* at 4°C to eliminate aggregates. The supernatant was collected, and the tubulin concentration was quantified by absorption spectroscopy using a nanodrop as described in ref.^34^. To induce polymerisation, 1 mM of Dithiothreitol (DTT), 2 mM GTP and 10% DMSO were added to the tubulin. The resulting solution was incubated for 30 min at 37°C, followed by the addition of taxol to a final concentration of 40 µM. The solution was incubated for a further 10 min at 37°C. Polymerised microtubules were then centrifuged at 70,000 x *g* for 10 min at 22°C, the supernatant was discarded, and the microtubule pellet was rinsed twice with BRB80T (BRB80 enriched with 20 µM taxol). Finally, the pellet was resuspended with the appropriate volume of BRB80T to get a microtubule stock at 20 µM.

To generate GMPCPP-stabilised, rhodamine labelled microtubules, unlabelled porcine tubulin and rhodamine-labelled porcine tubulin (#T240 and #TL590, respectively, Cytoskeleton) were resuspended at 5 mg ml^-1^ in ice-cold BRB80 (80 mM K-PIPES, 2 mM MgCl_2_, 0.5 mM EGTA, pH 6.9) supplemented with 1 mM GTP (Roche) and 1 mM DTT. A microtubule seed stock was prepared at a final tubulin concentration of 50 µM, comprised of 20% rhodamine-tubulin, 20% biotin-tubulin and 60% unlabelled tubulin, in ice-cold BRB80 supplemented with 1 mM GMPCPP (Jena Bioscience, #NU-405S). This microtubule seed stock was divided into 1 µL aliquots and stored in liquid N_2_. On the day of the experiment, an aliquot was thawed on ice for 5 min before being transferred to 37°C for 30 min. After resuspending in BRB80 supplemented with 0.5 mM GMPCPP, seeds were spun at 14,000 x *g* for 8 min, and the supernatant was removed to clear residual monomeric tubulin. The seed pellet was diluted in BRB80 enriched with 0.5 mM GMPCPP down to 1 µM and kept at RT until required.

### Microtubule co-sedimentation assay

Equilibrium binding experiments (Figs. 2b & c) were performed at 25°C in BRB80 buffer using taxol-stabilised microtubules. Taxol-stabilised microtubules were centrifuged at 70,000 x *g* for 10 min then resuspended at 20 µM in BRB80 supplemented with 20 µM taxol. For determination of the binding constant in the presence of AMPPNP (Jena Bioscience, #NU-407-10), Klp98A [1-377] *wild-type* (or *Δ6*) was pre-incubated with 5 mM AMPPNP for 5 min. Reaction mixtures were then prepared, comprised of Klp98A with increasing concentrations of polymerised tubulin (between 0 and 10 µM) in the presence of 20 µM taxol. Each 100 µL reaction was incubated at RT for 30 min and then centrifuged at 70,000 x *g* for 10 min at 22°C. The supernatant was collected, and the pellet was then gently rinsed twice with warm BRB80 buffer supplemented with 20 µM taxol. The washed pellet was resuspended in cold BRB80 buffer containing 10 mM CaCl_2_. Equal amounts of the supernatant and pellet samples were loaded onto an SDS-PAGE gel followed by Colloidal Coomassie blue staining. The signals of Klp98A-[1-377] *wild-type* (or *Δ6*) in the supernatant and pellet were then quantified using ImageJ, and then GraphPad Prism was used for curve fitting. For determination of the binding constant of the nucleotide-free Klp98A-[1-377] (Fig. 2c), the same procedure was followed, except that the AMPPNP incubation was omitted.

### Kinesin micropatterning

For protein micropatterning on PEG-silane passivated coverslips, cleanroom-grade coverslips (22 x 22 mm; Nexterion) were surface-activated under pure oxygen using a plasma cleaner. They were then immediately incubated with PEG-silane (30 kD; PSB-2014; Creative PEGWorks) at 1 mg.ml^-1^ in 96% EtOH/0.1% HCl, in the dark and under argon gas to prevent oxidation of the PEG-silane. This incubation lasted for anywhere between a week and a month to ensure the coverslips were fully coated. On the day of the experiment, plexiglass slides and coverslips were washed sequentially with 96% EtOH, two rounds of fresh MilliQ water and then dried fully under nitrogen gas. The imaging chamber was assembled by mounting the plexiglass slide with double-sided tape and placing the coverslip on top. The double-sided tape was pre-cut to create an array of three flow cells, with an approximate final volume of 10 µL per chamber (AR-90880; Adhesive Research; cut with a Graphtec CE6000 cutting plotter). Micropatterning was then performed using the method described by Strale and colleagues ^35^. Briefly, the flow cell chamber was then filled with a photosensitizer, (4-benzoylbenzyl)trimethylammonium bromide (BBTB) at 50 mM in 0.1 M sodium bicarbonate, pH 8.3 (for full details of synthesis, see ref. ^19^) and exposed to UV light using a UV-projector mounted in a TIRF microscope (1 s-exposure, see ref. ^19^ for description of the UV-patterning module). The shape of the UV illumination beam was controlled using a DMD board, and the beam focused on the glass/buffer interface to ensure accurate projection onto the coverslip. Following UV exposure, the chamber was washed with five flow cell volumes (this amount was used for all subsequent wash steps) of 0.1 M carbonate buffer (pH 8.3), followed by injection of 50 µg.ml^-1^ GFP-nanobody (His TEV GFP-binding protein 3X Cys, described in ref. ^19^) in 0.1 M HEPES, pH 7.4. After a 2 min incubation, the chamber was washed with 0.1 M HEPES, pH 7.4, and then quenched with PLL-PEG (poly-L-lysine fused to PEG) at 0.1 mg.ml^-1^ in 10 mM HEPES, pH 7.6 for 2 min. This was followed by a third wash with 0.1 M HEPES, pH 7.4, and then the addition of another quenching agent, K-Casein (1 mg.ml^-1^ in water) for 2 min to ensure there will be no subsequent non-specific binding of the protein of interest. After a final wash with 0.1 M HEPES, pH 7.4, the chamber was ready to add a GFP-tagged kinesin for gliding assays.

### *In vitro* kinesin motility assays

Microtubule gliding assays were performed in GFP-nanobody micropatterned flow chambers described above (protein micropatterning section). Such an arrangement maximises the amount of kinesins that remain active and with the right orientation ^19^. Wild-type or mutant Klp98A-[1-400]-PX-GFP (at 50 nM unless specified otherwise) was injected into the chamber in imaging buffer (BRB80 supplemented with 0.1 mg.ml^-1^ K-Casein, 40 µM DTT, 64 µM D-glucose, 160 µg.ml^-1^ glucose oxidase, 20 µg.ml^-1^ catalase, 0.1% methylcellulose and 1 mM ATP) and incubated for 3 min. The chamber was then washed with 5 flow cell volumes of imaging buffer and an image was taken to evaluate the amount of kinesin bound to the micropattern in the GFP channel. GMPCPP-stabilised microtubules (0.33 µM) were then flowed into the chamber diluted in imaging buffer. Movie acquisition was initiated 30 s after the addition of microtubules.

For single particle assays, glass coverslips (22 x 22 mm; Nexterion) and slides were cleaned under oxygen using a plasma cleaner at 0.4 mBar for 5 min. Flow-cells were assembled using pre-cut double-sided tape, and the three chambers immediately perfused with 0.1 mg.ml^-1^ PLL-PEG in 10 mM HEPES, pH 7.6. After a 5 min incubation, chambers were washed with 5 flow cell volumes of BRB80, and then GMPCPP-stabilised rhodamine seeds (0.33 µM in BRB80) were then injected into the chamber and let sit for 5 min. The chamber was then washed with imaging buffer, followed by addition of 1 nM GFP-tagged kinesin. To minimize the effects of GFP photobleaching, we used an Alexa488-conjugated anti-GFP nanobody in these experiments. Specifically, in these experiments, 50 nM Klp98A-[1-400]-PX-GFP (*wild-type* or *Δ6* mutant), was pre-incubated with an equimolar concentration of GFP-booster (gba488, ChromoTek) for 5 min on ice. The kinesin: GFP-booster mixture was then diluted to 10 nM in elution buffer [20 mM HEPES, 300 mM KCl, 2 mM MgCl_2_, 20% glycerol, 0.02 mM ATP, 50 mM Arginine, 50 mM K-Glutamate, 5 mM EGTA, pH 7.7] and then to 1 nM in imaging buffer, ready for addition into the chamber.

### Measurement of ATP hydrolysis rates

All ATP hydrolysis experiments were performed at room temperature (25°C) in a 384-well plate using a CLARIOstar Plus (BMG Labtech) at a final volume of 20 µl per well. Steady-state ATPase rates were measured using the pyruvate kinase/lactate dehydrogenase–linked assay as previously published ^36^, at increasing ATP concentrations between 0 and 2 µM. The basal ATPase activity was measured using 1.5 µM Klp98A-[1-377] (*wild-type* and *Δ6* variants) for the basal coupled-assay as described in ref.^18^. The absorbance at 340 nm was read for 500 cycles of 32 seconds. The data were analysed using MARS Data Analysis Software from BMG Labtech to obtain the kinetic variables.

The MT-stimulated ATPase activities of Klp98A [1-377] (*wild-type* and *Δ6* variants) using 5 to 50 nM of kinesin were determined by measuring the ATPase activity in the presence of increasing microtubule concentrations between 0 and 10 µM. Experiments were performed in triplicate and averaged data points are shown with error bars ± SD. *k*_cat_ and *K*_M_ values were calculated by fitting the experimental data to equation “Michaelis-Menten” in Prism software (GraphPad).

### Stopped-flow kinetic assays

To measure the mant-ADP release rate constant, *k_off_^mD^* in solution, 1 µM wt or mutant Klp98 head domain was incubated with 4 µM mant-ADP, flushed against 2 mM ATP, and the fall in fluorescence due to mant-ADP unbinding fit with a single exponential^37^. To measure the bimolecular rate constant for mant-ATP binding in solution, 1 µM Klp98 head domain (wt or Δ6 mutant) without any nucleotide was flushed against varying concentration of mant-ATP. The rise in fluorescence, k_obs_, was plotted against [mant-ATP] and fit to a line, where the slope is k_on_^mantATP^. To measure the microtubule binding and ADP release rates, 1 µM Klp98 head domain was incubated with 4 µM mant-ADP and was then flushed against varying concentrations of Mt containing 2 mM ATP to prevent mant-ADP rebinding. The fall in fluorescence due to mant-ADP release was fit to a biexponential, and the rate constant for the fast phase taken as the release rate. The reaction was modelled as sequential steps of microtubule binding followed by mADP release, and the observed off-rates at different [Mt] were fit by the equation:

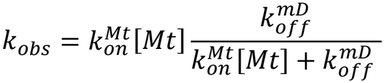

Where *k^Mt^_on_* is the bimolecular on-rate for microtubule binding and *k^mD^_off_* is the microtubule-stimulated mant-ADP off-rate, and [Mt] is the microtubule concentration. All experiments were carried out at 21^°C^ using an Applied Photophysics SX20 spectrofluorometer at 356-nm excitation with a 395 long-pass emission filter in the buffer consisting of 20 mM HEPES, 150 mM NaCl, 5 mM MgCl_2_ and 1 mM TCEP, pH 7.5.

## Light Microscopy

Imaging of *Drosophila* nota was performed on a custom-built SDC microscope based on a Nikon TiE stand equipped with a perfect focus system, a fast Z piezo stage (ASI), a 60X numerical aperture (NA) 1.4 Plan Apo Lambda objective, a spinning disk head (Yokogawa CSU-X1) and a Photometrics Prime 95B back-illuminated sCMOS camera synchronised with the spinning disk wheel. Excitation was provided by 488 nm (150 mW OBIS LX), 561 nm (100 mW OBIS LX) and 637 nm (140 mW OBIS LX) solid-state lasers fibred within a Cairn laser launch and imaged using dedicated single bandpass filters for each channel (Chroma 525/50, Chroma 595/50 and Chroma 680/40). Each channel was acquired sequentially using a fast filter wheel (Cairn Optospin). For movies of live *Drosophila* tissue, images were taken at 10-sec intervals (25 slices, z-spacing of 0.5 µm). TIRF imaging for *in vitro* experiments was performed on the same microscope, in this case using a PLAN Apochromat Apo Lambda 100X NA 1.45 objective. The TIRF illumination arm uses an azimuthal illumination module (iLas2, Roper France) modified with a large collimator to fill up the camera field of view (Cairn). Image acquisition is performed using a Photometrics Prime 95B back-illuminated sCMOS camera synchronised with the azimuthal illumination through dedicated single bandpass filters for each channel (same as those mounted for the SDC arm, except that the far red filter is a Chroma 655LP). To ensure a uniform depth of field across all wavelengths, the TIRF angle was set independently for each channel. The entire set-up is synchronised at the hardware level to enable fast acquisition, using a Zynq-7020 Field Programmable Gate Array (FPGA) stand-alone card (National Instrument sbRIO 9637) running custom code. For both SDC and TIRF imaging, the entire stand and objective were maintained at 25°C using a temperature-controlled enclosure (Digital Pixel Microscopy) to minimise temperature fluctuations between experiments. All acquisition was controlled using the Metamorph software (v7.10.1.161).

For protein micropatterning, a custom-built UV-LED/DMD path was added onto this TIRF/SDC set-up. Technical details about this micropatterning module, and its control via Metamorph were previously described^19^.

### Light microscopy image processing

Image processing was performed using Fiji/ImageJ 1.53f and MATLAB 2020b (MathWorks) using custom codes. Adobe Illustrator 2026 was used for the assembly of figures. Image intensity was colour-coded using lookup tables from either ImageJ or the following collection by Dr James Manton: https://github.com/jdmanton/ImageJ LUTs.

For time-lapse TIRF movies, correction for spatial drift between successive frames was performed using a RUST GPU-accelerated code available on our GitHub page (https://github.com/deriverylab/RUST_registration). Drift was measured in the channel with the highest signal/noise ratio (based on the cross correlation between successive frames), and the correction was then applied to all the channels in the movie.

For visualisation purposes, images of dim GFP motors were processed with a Wavelet “à trous” denoising filter available on our GitHub page (https://github.com/deriverylab/RUST_wavelet).

### Micropatterned Signal Intensity

For quantification of the signal intensity in micropatterned regions, the intensity (minus the camera background) was measured in a circular region of interest (ROI) of fixed size. This same ROI was used to measure the intensity of an unpatterned ‘control’ region, and the amount of signal intensity on the pattern was calculated by subtracting one from the other:

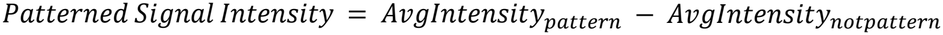

This parameter is not normalised, and as such is only valid when comparing the same fluorophore under identical imaging conditions.

### Analysis of Kymographs

To visualise motor dynamics during single-molecule assays and analyse microtubule gliding speeds, kymographs were generated using the ImageJ plugin, ‘Kymo Toolbox’, developed by Fabrice Cordelières ^38^. For gliding assays, movies were first projected in time, so the entire trajectory taken by each microtubule was visible. Each path was manually traced using a segmented line and then saved as an ROI. These ROIs were used to draw all kymographs simultaneously for each movie using the ‘Multiple Draw Kymo’ function.

### Single particle tracking & Mean Square displacement (MSD) analysis

To acquire single-particle movies, the camera was operated in streaming mode on a single z-plane, resulting in an effective framerate of 8.4 fps. Prior to automated spot detection, a mask was generated using the microtubule channel so only GFP-tagged kinesin molecules on microtubules were considered. This minimised noise in the detection, thereby improving the data quality. The mask was generated using a machine-learning based software, Ilastik ^39^. Once the mask had been applied to the GFP channel, particles were detected automatically in a threshold-free manner by 2D Gaussian fitting using the TwoTone TIRF-FRET MATLAB package ^40^. Particle trajectories were then tracked automatically using a MATLAB implementation by D. Blair and E. Dufresne of the IDL particle tracking code initially developed by D. Grier, J. Crocker and E. Weeks (http://site.physics.georgetown.edu/matlab/index.html).

Mean squared displacement (MSD) analysis of Klp98A tracks was performed using the MATLAB plugin MSD analyser ^41^. Briefly, the MSD of segments of increasing duration (delay time *t*) was computed:

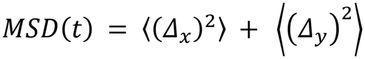

The ‘weighted mean’ was then computed per delay time from all the individual traces, and then plotted as a function of the delay time:

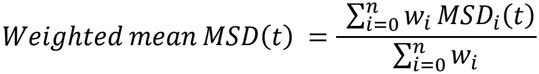

Where *n* corresponds to the number of motor tracks, *MSD_i_*(*t*) is the MSD value for track *i* and delay time *t*, and *w_i_* is the total number of points averaged to calculate *MSD_i_*(*t*).

Two models were then used to fit the weighted MSD curves depending on whether the motion was purely diffusive or if there was also directed motion. In the case of simple diffusive motion, the diffusion coefficient, *D*, could be computed from a linear fit: *MSD*(*t*) = 4*Dt*. By comparison, if the motor also displayed processive motion, this was accounted for by the addition of a quadratic component. The average velocity, *v*, could then be computed along with *D* by fitting the MSD data with the function:

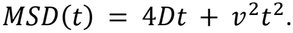

### Crystallization and structure determination

*Wild-type* Klp98A-[1-377] crystals were obtained using the hanging drop vapor diffusion method at 290 K. Drops were set up by mixing 1 µl of the protein (Klp98A-[1-377] at 10-15 mg.ml^−1^) and 1 µl of the reservoir solution containing 14-22% PEG 3350 (w/v) and 0-0.3M K-Formate. The crystals appeared after a few days. Crystals were cryo-cooled in liquid nitrogen in a final solution containing 100 mM K-Formate, 18% PEG and 20% Glycerol. X-ray data sets were collected at 100 K at the Proxima 2A beamline (λ = 0. **0.98010** Å, SOLEIL synchrotron, France). The diffraction data sets were processed using the automated pipeline AutoProc ^42^ that executes XDS^43^, Pointless ^44^ and Aimless ^45^ of the CCP4 suite ^46^. The phasing was done using Phaser ^47^ and KIF1A phases (PDB: 1VFZ). This model was extended by iteratively using Buster ^48^and Coot ^49^. The statistics for favoured, allowed and outlier Ramachandran angles are 96.82%, 2.69% and 0.49%, respectively.

### Small-angle X-ray scattering

SAXS data were collected on the SWING beamline (synchrotron SOLEIL, Saint-Aubin, France). Purified Klp98A-[1-377] (*wild-type* and *Δ6* variants) were incubated for 15 min on ice, and then samples were centrifuged at 20,000 × *g* for 10 min at 4°C prior to the analysis. 45 μL of the protein at 4.43 mg.ml^−1^ (70.4 µM) was injected in SEC column S200i 5/150 (GE Life Sciences, Velizy-Villacoublay, France) with a buffer containing 20 mM HEPES, 1 mM DTT, 150 mM NaCl, 5 mM MgCl_2,_ pH 7.5. All datasets were processed using the Foxtrot software (version 3.5.9) (Xenocs Soleil Synchrotron, Sassenage, France) ^50^, then Rg value calculations were performed using the Primus software ^51^.

### Cryo-EM sample preparation

To polymerize microtubules, unlabelled porcine tubulin was reconstituted at 2.5 mg.ml^-1^ in BRB80 buffer as described before, and centrifuged for 10 minutes at 436,000 x *g* at 4°C to remove aggregates. The supernatant was recovered, supplemented with 1 mM GMPCPP, incubated for 5 min on ice and then polymerized for 2 h at 37°C. Microtubules were pelleted by centrifugation at 20,000 x *g* for 10 minutes at 25°C, the supernatant was discarded, the pellet was washed with warm BRB80 buffer and then spun again using the same settings. The resulting pellet was resuspended in warm BRB80 and the concentration of polymerized microtubules was estimated by absorption spectroscopy using a nanodrop as described in ref.^34^. For this, 2 µl of microtubules were mixed with 2 µl of BRB80 buffer supplemented with 100 mM CaCl_2_ and incubated for 10 minutes to promote depolymerization. The microtubule concentration was estimated using an extinction coefficient of 115,000 M^-1^ cm^-1^. Finally, microtubules were diluted to 4 µM in BRB80 for grid preparation. Monomeric His-tagged Klp98A-[1-377] protein was used at high concentration (100-150 μM) and incubated with 1 mM AMPPNP when appropriate before grid application.

For grid preparation, 4 µl of microtubules were applied to freshly glow-discharged Quantifoil R2/2 or R1.2/1.3 300-square-mesh gold grids (Quantifoil) and incubated for 30 seconds. The grids were then manually blotted and 4 µl of Klp98A (nucleotide-free or supplemented with AMPPNP) were added to the grids and incubated for 30 seconds. Finally, the grids were manually blotted, additional 4 µl of Klp98A were applied and the grid was loaded in a Vitrobot IV (Thermo Fisher) at 100% humidity and 25 °C, incubated for 30 s and blotted for 1.0–2.5 s before being plunged into liquid ethane.

### Cryo-EM data collection and processing

Samples were imaged using a FEI Titan Krios (300 kV) equipped with a K3 detector and energy filter (20 eV slit size, Gatan) using automated data collection (Thermo Fisher EPU). Movies were acquired at 81,000-fold magnification (0.930 Å or 0.826 Å/pixel for the nucleotide-free or AMPPNP samples, respectively) with a 100-µm objective aperture. Movies were acquired operating in electron counting super-resolution mode for approximately 2 s and a total exposure dose of ∼35 e/Å^2^ with a nominal defocus range of −1.0 to −3.0 µm.

CryoSPARC v.4.6.2^52^ and the MiCSPARC^53^ processing pipeline were used to perform the following image processing steps (see Fig. S3). Movies were imported into cryoSPARC v4.6.2 for patch motion correction and patch contrast transfer function (CTF) estimation (see Fig. S3). Templates for each dataset were generated using template-free filament tracing in cryoSPARC with a 300-500 Å filament diameter and 82 Å separation between segments. Particles were extracted using a 560-pixel box then Fourier cropped to 140p (∼4 Å/pix) and subjected to several rounds of 2D classification. Classes with a single decorated tube were selected and used as templates for template-based filament tracing in cryoSPARC, and particles were processed as described before. Note that decoration was close to 100%.

The initial filament picks were used to guide an extrapolation algorithm to sample potential filament positions across the micrographs. To create references for protofilament sorting, particles were fed into six different helical refinement jobs with theoretical helical parameters corresponding to potential helical configurations in the dataset^53^. The resulting volumes were used as references for protofilament sorting by one round of heterogeneous refinement. Most of the microtubules were assigned to 3-start 14-protofilament microtubules, as expected for GMPCPP-stabilized microtubules. To align the microtubules, the particles were then used for helical reconstruction with non-uniform refinement using the theoretical helical parameters (rise 8.79 Å, twist −25.7°), global- and local-CTF refined and then symmetry-expanded 14-fold using the refined helical parameters (rise 8.87 Å, twist −25.7°). The in-plane (psi) and microtubule rotation (phi) angles were corrected between local refinement jobs.

To align the protofilaments and generate an average αβ-tubulin repeat, a mask was generated around a single protofilament using UCSF ChimeraX 1.9, selecting the protofilament with the best kinesin density. The full microtubule volume was then recentred to the mask centre-of-mass and the particles were re-extracted with a box size of 210 pix and recentred using aligned shifts. The particles were then used for homogeneous reconstruction and local refinement. To correct the register of the protofilament, the particles were subjected to 3D classification with 10 classes and limited to 12 Å. Classes corresponding to each register were reconstructed and refined individually using the same parameters as described before. The resulting volumes were then used for a further 3D classification with 2 classes, then one of them was shifted by 41 Å in Z, aligned using the volume alignment job and locally refined together, then global- and local-CTF refined. Finally, duplicated particles were removed, and the remaining ones were subjected to local motion correction (both reference-based and reference-free). The resulting particles were subjected to a final round of local refinement using the parameters described before, generating a 2.79 Å resolution (cryoSPARC FSC_0.143_) consensus density map for Klp98A WT nucleotide-free, and a 2.64 Å resolution (cryoSPARC FSC_0.143_) consensus density map for Klp98A WT AMPPNP.

Model building was performed using the KIF1A nucleotide-free structure as a reference (PDB 8UTS ref.^12^) and mutated using chainsaw^54^ in the CCP4 suite ^46^. Iterative real-space model-building, refinement and validation were carried out in Coot^49^ and MolProbity ^55^ in the phenix suite ^47^.

## Molecular Dynamics

The starting structures were AlphaFold 3 models of Klp98A WT and Δ6 mutant bound to an αβ-tubulin repeat. Critically, both models have identical starting positions of key elements of the nucleotide pocket (i.e., switch-1, switch-2, P-loop and pre-α0 elements). To ensure correct placement of the ADP molecule, our Klp98A ADP crystal structure was aligned to the Klp98A WT AlphaFold model using the nucleotide pocket as a reference, and the ADP was placed in position in both WT and Δ6 mutant models, making sure that the critical interactions with the nucleotide are well represented. Simulations were carried out with OpenMM^56^. A solvent box with 1 nm padding and 100 mM NaCl was added. The AMBER14 force field^57^ with GAFF parameters for ADP was used with a non-bonded cutoff of 1 nm, particle-mesh Ewald summation, constrained bonds to hydrogen, rigid water and a hydrogens mass of 2. A Langevin integrator with a time step of 4 fs, a temperature of 300 K and a friction of 1 ps^-1^ was used. An equilibration run of 500 ps with heavy atom restraints was followed by a 5 μs production run per repeat, with snapshots saved every 500 ps. 6 repeats were run per protein.

## Data availability

The Klp98A [1-377] ADP crystal structure has been deposited in the Protein Data Bank (PDB) under accession number 51FS. The Klp98A [1-377] bound to microtubules cryo-EM structures have been deposited in the PDB and Electron Microscopy Data Bank (EMDB) under accession numbers 51FT and EMD-101102 (AMPPNP state) and 51FU and EMD-101103 (nucleotide-free state).

---

**Supplementary Movie 1** Dividing SOPs of indicated genotypes were imaged live by spinning disk confocal microscopy. iDelta^20^ is used as a marker of Sara endosomes, and Pon labels the anterior pIIb cell. Dashed line: pIIa cell outlines. Note that Sara endosomes are not targeted to the central spindle region in *Klp98A^Δ47/Δ6^* flies, contrary to Klp98A*^Δ47/+^* controls. Also note that while Sara endosomes segregate asymmetrically into the pIIa daughter cells in *Klp98A^Δ47/+^* controls, they segregate symmetrically in *Klp98A^Δ47/Δ6^* flies. This movie corresponds to Fig. 2d/e. Scale bar: 5 µm.

**Supplementary Movie 2** Timelapse of a microtubule gliding assay with *wild-type* Klp98A or Klp98A^Δ6^ mutant. Briefly, anti-GFP nanobodies were micropatterned as disks onto a glass coverslip passivated with PEG-Silane (see methods). Dimeric, GFP tagged Klp98A motors (cyan) were then added, followed by fluorescent microtubules stabilized with GMPCPP (red) followed by imaging by TIRF microscopy. Note that while with *wild-type* Klp98A, microtubules glide onto the micropattern, microtubules are static in Klp98A^Δ6^, indicating a complete lack of motility of this mutant. However, microtubules adhere to the motor micropattern in both cases, indicating that Klp98A^Δ6^ is not impacted in its ability to bind to microtubules. This movie corresponds to Fig. 2e. Scale bar: 10 µm.

**Supplementary Movie 3** Fluorescent microtubules stabilized with GMPCPP were adsorbed passively onto a glass coverslip passivated with PLL-PEG (see methods). Dimeric, GFP tagged Klp98A motors were then added in the presence of ATP and imaged by TIRFM. Right-hand panels show representative kymographs of motility events of *wild-type* Klp98A and Klp98A^Δ6^ motor domains on microtubules. This movie corresponds to Fig. 2h. For visualisation purposes, images of GFP motors were processed with a Wavelet “à trous” denoising filter (see methods). Scale bars: 5 µm and 10 µm/1 s for kymographs.

**Supplementary Movie 4** Timelapse of a microtubule gliding assay with *wild-type* Klp98A or Klp98A^Δ6^ H166L mutant, as in Supplementary Movie 2. Note that both *wild-type* Klp98A and Klp98A^Δ6^ H166L glide onto the micropattern. This movie corresponds to Fig. 5g. Scale bar: 10 µm.

## Acknowledgments

This work was supported by the Medical Research Council, as part of United Kingdom Research and Innovation (UK Research and Innovation; grant no. MC_UP_1201/13 to E.D.; MC_UP_1201/33 to J.G.G.), the Human Frontier Science Program (Career Development Award grant no. CDA00034/2017 to E.D.), a SNSF Project Grant (No. 310030_208120 to MW) and a SNSF Starting Grant (No. TMSGI3_211309 to MW). K.E.M. is supported by the Wellcome Trust through a Sir Henry Wellcome Postdoctoral Fellowship (220480/Z/20/Z). We thank Nicolas Chiaruttini for help with automated microtubule segmentation, as well as C. Lau for help with a local implementation of AlphaFold2/3. We are grateful to J. Grimmett, T. Darling and I. Clayson for maintenance of the LMB scientific computing infrastructure, and the MRC Laboratory of Molecular Biology Electron Microscopy Facility for access and support of electron microscopy sample preparation and data collection. We thank the LMB Baculovirus facility for growing insect cells. We thank the electronics workshop of the LMB, in particular M. Kyte for his help with the Field Programmable Gate Array hardware required for precise synchronization of our microscope. For the purpose of open access, the MRC Laboratory of Molecular Biology has applied a CC BY public copyright licence to any Author Accepted Manuscript version arising.

---

**Figure S1.**
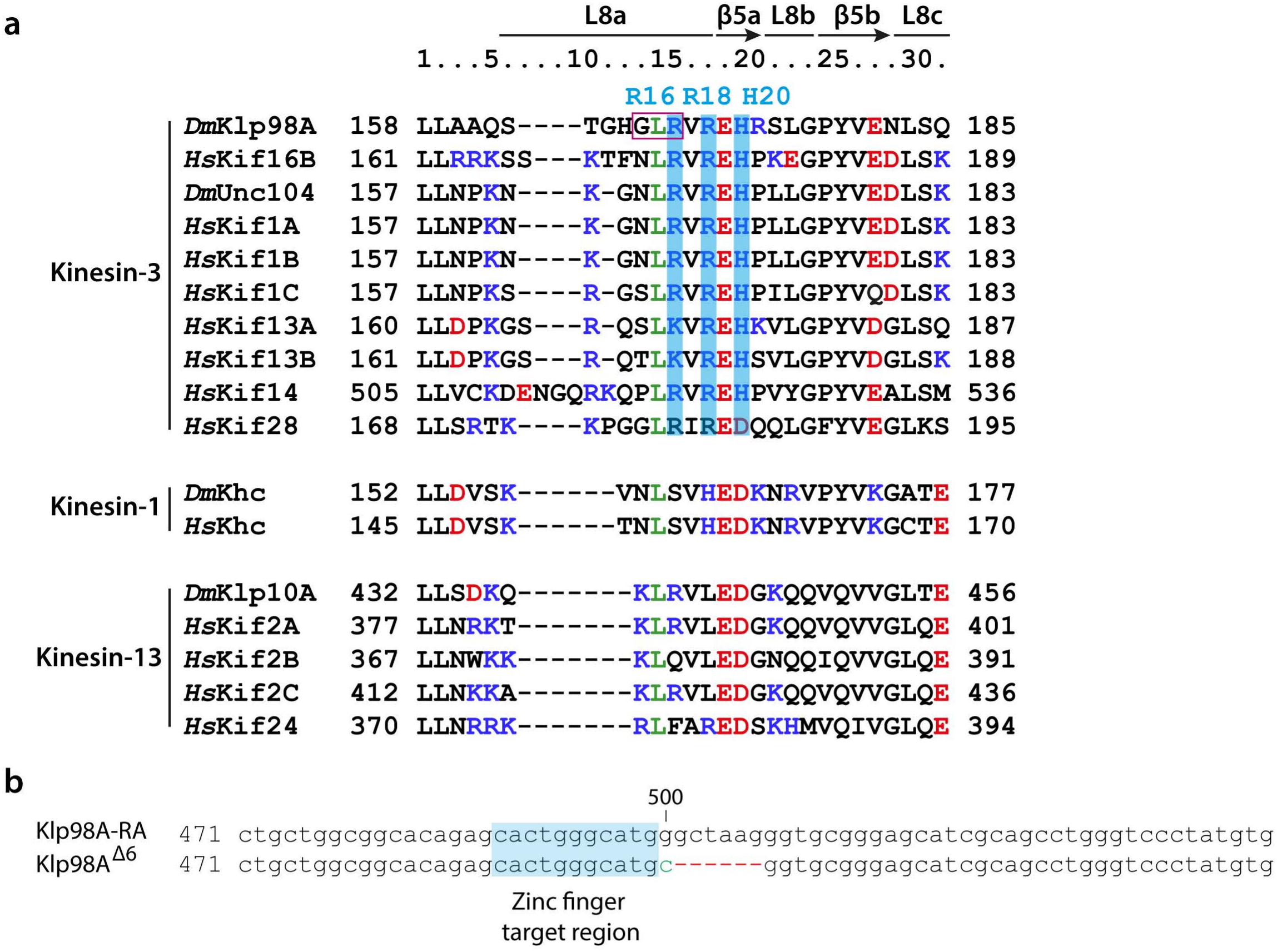
Sequence alignments of the L8 loop in various Kinesins. (a) Sequence alignment comparing various kinesins-1, 3 and 13. Note the conservation of residues R169 amongst Kinesin-3s, and the conservation of the L168 (green) amongst all kinesins. (b) Sequence alignment of *Klp98A* and *Klp98A^Δ6^* in the region corresponding to L8.

**Figure S2.**
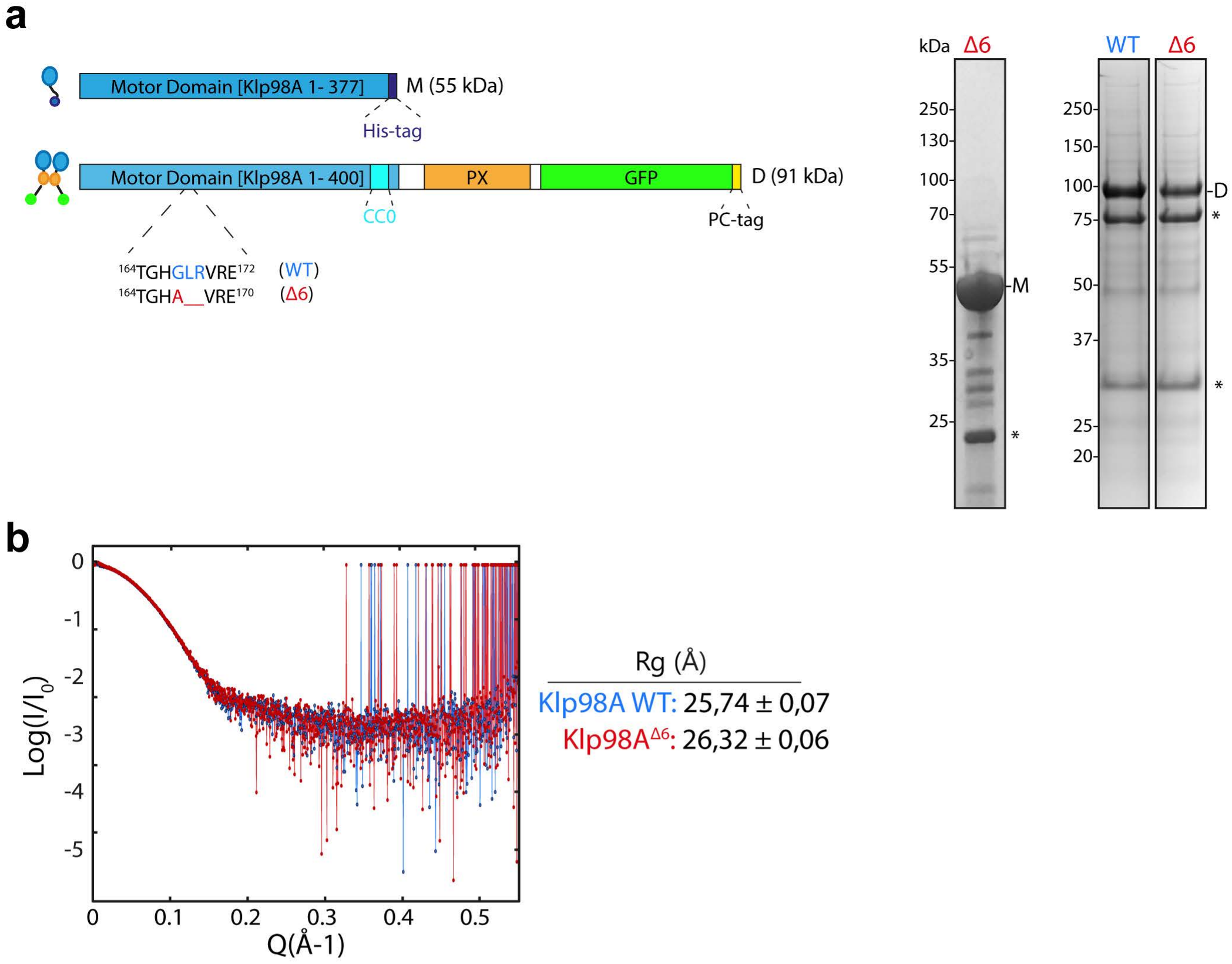
Characterisation of the proteins used in this study. (a) Left: Cartoon illustrating the constructs used in this study. This panel is identical to Fig. 2a, reproduced here for convenience. Right: Representative Coomassie-stained SDS-PAGE gels of the different constructs used in this study. Molecular weight markers are indicated in kDa. * denotes contaminants. (b) Kratky plots obtained by small-angle X-ray scattering for Klp98A and Klp98A^Δ6^ monomeric motor domains. The plots show no significant difference, demonstrating that the mutation does not impact the folding of the Klp98A motor domain.

**Figure S3.**
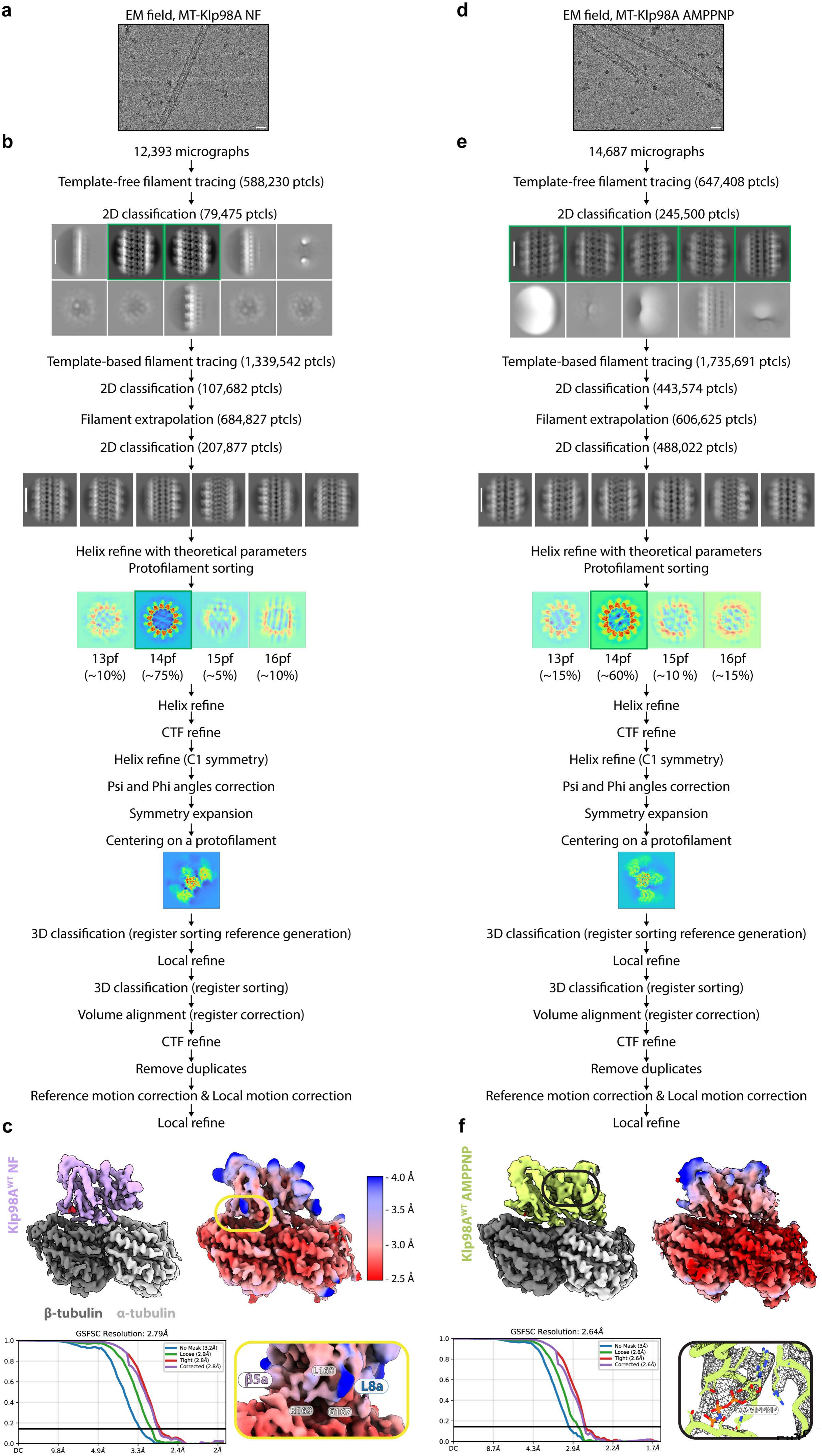
Cryo-EM processing pipeline details. (a, d) Representative cryo-EM field for the indicated datasets and (b, e) general processing pipelines. (c) Final map used for building the Klp98A-MT NF model, local resolution estimation and Fourier Shell Correlation (FSC). Inset shows detail of the L8-β5 region. Note the drop in local resolution for the L8a loop, highlighting its flexibility. (f) Final map used for building the Klp98A-MT AMPPNP model, local resolution estimation and Fourier Shell Correlation (FSC). Inset shows the map in the nucleotide pocket around the AMPPNP ligand. Scale bars: 30 nm (a, d), 22 nm (b, e).

**Supplementary Table 1.**
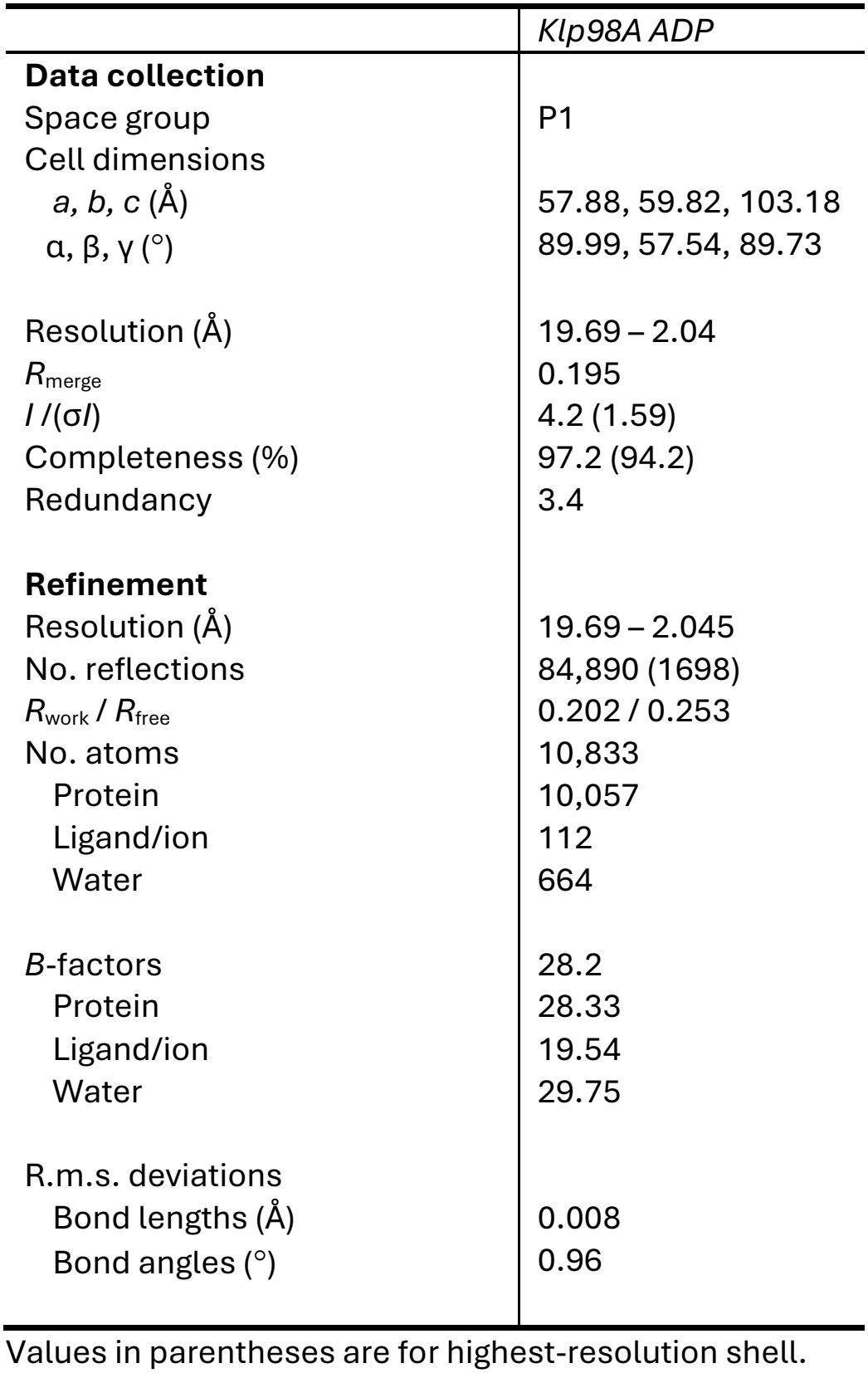
X-ray crystallography data collection and refinement statistics.

**Supplementary table 2.**
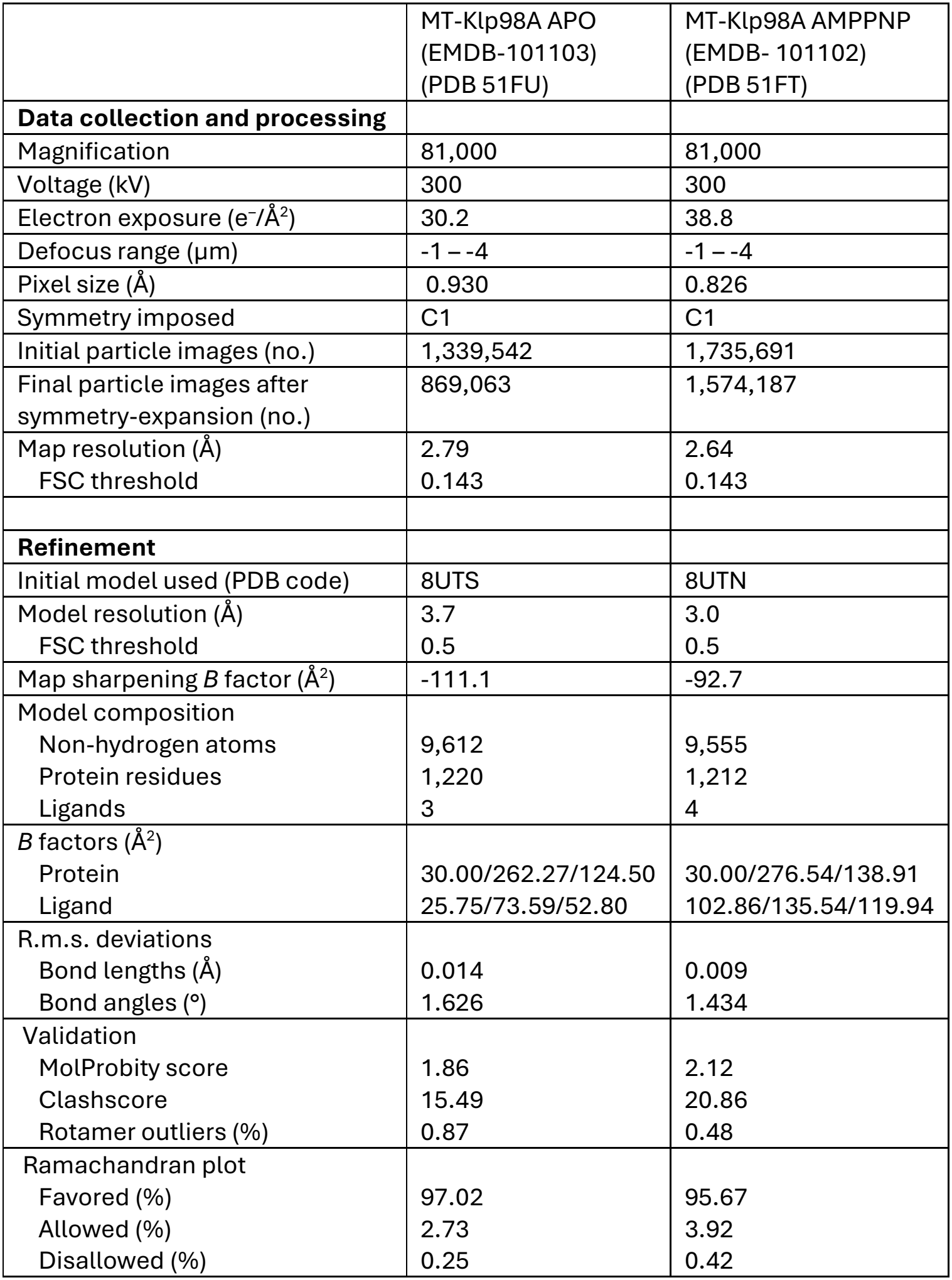
Cryo-EM data collection, refinement and validation statistics.

## References

1. Farkhondeh, A. et al. Journal of Neuroscience 35, (2015).

2. Ueno, H., et al. Dev. Cell 20, (2011).

3. Derivery, E. et al. Nature 528, 280–285 (2015).

4. Soppina, V., et al. Proc. Natl. Acad. Sci. U. S. A. 111, 5562–5567 (2014).

5. Soppina, V., et al. Mol. Biol. Cell 25, 2161–2170 (2014).

6. Hunter, B. et al. Protein Science 29, 1707–1723 (2020).

7. Atherton, J. et al. Elife 3, (2014).

8. Konishi, Y., et al. Nat. Neurosci. 12, 559–567 (2009).

9. Cetin, B., et al. bioRxiv (2025).

10. Ogawa, T. et al. Cell 116, 591–602 (2004).

11. Benoit, M. P. M. H. et al. Nature Communications 2021 12:1 12, 1–21 (2021).

12. Benoit, M. P. M. H. et al. Nature Communications 2024 15:1 15, 1–18 (2024).

13. Loubéry, S. et al. Curr Biol (2014) doi:S0960-9822(14)00917-8 [pii] 10.1016/j.cub.2014.07.054.

14. Loubéry, S., et al. Nat. Commun. (2017) doi:10.1038/ncomms15285.

15. Montagne, C. et al. Development 141, 2014–2023 (2014).

16. Coumailleau, F. et al. Nature 458, 1051–1055 (2009).

17. Loubery, S. et al. Methods Enzymol 534, 301–321 (2014).

18. Woehlke, G. et al. Cell 90, 207–216 (1997).

19. Watson, J. L., et al. J. Cell Biol. (2021) doi:10.1083/jcb.202009063.

20. Sablin, E. P. et al. Nature 380, (1996).

21. Kikkawa, M. et al. Nature 2001 411:6836 411, 439–445 (2001).

22. Benoit, M. P. M. H. et al. Nature Communications 2024 15:1 15, 5530-(2024).

23. Abramson, J. et al. Nature 2024 630:8016 630, 493–500 (2024).

24. Shibata, S. et al. Scientific Reports 2026 16:1 16, 487-(2026).

25. Atherton, J. et al. Nature Communications 2025 16:1 16, 6214-(2025).

26. Cross, R. A. Biopolymers 105, 476–482 (2016).

27. Cao, L. et al. Nature Communications 2014 5:1 5, 5364-(2014).

28. Alonso, M. C. et al. The EMBO Journal 1998 17:4 17, 945–951 (1998).

29. Mickolajczyk, K. J., et al. Biophys. J. 112, 2615–2623 (2017).

30. Planelles-Herrero, V. J. et al. doi:10.1038/s41556-022-01020-9.

31. Ben-Sasson, A. J. et al. Nature 2021 589:7842 589, 468–473 (2021).

32. Soppina, V., et al. Proc. Natl. Acad. Sci. U. S. A. 111, 5562–5567 (2014).

33. Sari, D., et al. Adv. Exp. Med. Biol. 896, 199–215 (2016).

34. Mahalingan, K. K., et al. Nat. Chem. Biol. 20, (2024).

35. Strale, P. O., et al. Adv. Mater. 28, 2024–2029 (2016).

36. De La Cruz, E. M., et al. Methods Enzymol. 455, 157–192 (2009).

37. Chen, G. Y. et al. Journal of Biological Chemistry 290, (2015).

38. Zala, D. et al. Cell (2013) doi:10.1016/j.cell.2012.12.029.

39. Berg, S. et al. Nat. Methods 16, 1226–1232 (2019).

40. Holden, S. J., et al. Biophys. J. 99, 3102–3111 (2010).

41. Tarantino, N. et al. J Cell Biol 204, 231–245 (2014).

42. Vonrhein, C., et al. Acta Crystallogr. D Biol. Crystallogr. 67, 293–302 (2011).

43. Kabsch, W. urn:issn:0907-4449 66, 125–132 (2010).

44. Evans, P. urn:issn:0907-4449 62, 72–82 (2005).

45. Evans, P. R. et al. urn:issn:0907-4449 69, 1204–1214 (2013).

46. Winn, M. D., et al. Acta Crystallogr. D Biol. Crystallogr. 67, 235–242 (2011).

47. Liebschner, D., et al. Acta Crystallogr. D Struct. Biol. 75, 861–877 (2019).

48. Bricogne, G., et al. Cambridge, United Kingdom: Global Phasing Ltd. (2011).

49. Emsley, P., et al. Acta Crystallogr. D Biol. Crystallogr. 66, 486–501 (2010).

50. Tencé-Girault, S., et al. Crystals 2019, Vol. 9, Page 271 9, 271 (2019).

51. Konarev, P. V., et al. J. Appl. Crystallogr. 36, 1277–1282 (2003).

52. Punjani, A., et al. Nat. Methods 14, (2017).

53. Zhang, D., et al. Acta Crystallogr. D Struct. Biol. 82, (2026).

54. Stein, N. J. Appl. Cryst 41, 641–643 (2008).

55. Williams, C. J., et al. Protein Sci. 27, 293 (2017).

56. Eastman, P. et al. Journal of Physical Chemistry B 128, (2024).

57. Case, D. A., et al. J. Chem. Inf. Model. 65, (2025).

