## Supplementary Table 1 for "Structural insights into the mechanical coupling of Kinesin-3s"

**Supplementary Table 1** – **X-ray crystallography data collection and refinement statistics**

|  | Klp98A ADP |
| --- | --- |
| **Data collection** |  |
| Space group | P1 |
| Cell dimensions |  |
| *a, b, c* (Å) | 57.88, 59.82, 103.18 |
| α, β, γ (°) | 89.99, 57.54, 89.73 |
| Resolution (Å) | 19.69 – 2.04 |
| *R*_merge_ | 0.195 |
| *I* /(σ*I*) | 4.2 (1.59) |
| Completeness (%) | 97.2 (94.2) |
| Redundancy | 3.4 |
| **Refinement** |  |
| Resolution (Å) | 19.69 – 2.045 |
| No. reflections | 84,890 (1698) |
| *R*_work_ / *R*_free_ | 0.202 / 0.253 |
| No. atoms | 10,833 |
| Protein | 10,057 |
| Ligand/ion | 112 |
| Water | 664 |
| *B*-factors | 28.2 |
| Protein | 28.33 |
| Ligand/ion | 19.54 |
| Water | 29.75 |
| R.m.s. deviations |  |
| Bond lengths (Å) | 0.008 |
| Bond angles (°) | 0.96 |

Values in parentheses are for highest-resolution shell.
