## Supplementary Table 2 for "Structural insights into the mechanical coupling of Kinesin-3s"

**Supplementary table 2 - Cryo-EM data collection, refinement and validation statistics**

|  | MT-Klp98A APO  (EMDB-101103)  (PDB 51FU) | MT-Klp98A AMPPNP (EMDB- 101102)  (PDB 51FT) |
| --- | --- | --- |
| **Data collection and processing** |  |  |
| Magnification | 81,000 | 81,000 |
| Voltage (kV) | 300 | 300 |
| Electron exposure (e^–^/Å^2^) | 30.2 | 38.8 |
| Defocus range (μm) | -1 – -4 | -1 – -4 |
| Pixel size (Å) | 0.930 | 0.826 |
| Symmetry imposed | C1 | C1 |
| Initial particle images (no.) | 1,339,542 | 1,735,691 |
| Final particle images after symmetry-expansion (no.) | 869,063 | 1,574,187 |
| Map resolution (Å)  FSC threshold | 2.79  0.143 | 2.64  0.143 |
| **Refinement** |  |  |
| Initial model used (PDB code) | 8UTS | 8UTN |
| Model resolution (Å)  FSC threshold | 3.7  0.5 | 3.0  0.5 |
| Map sharpening *B* factor (Å^2^) | -111.1 | -92.7 |
| Model composition  Non-hydrogen atoms  Protein residues  Ligands | 9,612  1,220  3 | 9,555  1,212  4 |
| *B* factors (Å^2^)  Protein  Ligand | 30.00/262.27/124.50  25.75/73.59/52.80 | 30.00/276.54/138.91  102.86/135.54/119.94 |
| R.m.s. deviations  Bond lengths (Å)  Bond angles (°) | 0.014  1.626 | 0.009  1.434 |
| Validation  MolProbity score  Clashscore  Rotamer outliers (%) | 1.86  15.49  0.87 | 2.12  20.86  0.48 |
| Ramachandran plot  Favored (%)  Allowed (%)  Disallowed (%) | 97.02  2.73  0.25 | 95.67  3.92  0.42 |
